# An IL-10 Driven Cellular Interaction Network Regulates Resolution of Intestinal Inflammation

**DOI:** 10.64898/2026.12.17.774760

**Authors:** Jinwen Yin, Yi Liu, Jiaqi Yang, Xinxing Li, Fan Wu, Zhiyi Ji, Xiaoyu Chen, Jiehao Lei, Xiawei Liu, Xiaoyu Zhang, Yuqiang Yu, Jie Zhang, Shiyuan Lu, Chaohui Yu, Zhe Shen, Yan Chen, Francis K-M Chan, Young Li

## Abstract

Human mutations in interleukin 10 (IL-10) or its receptors lead to early onset inflammatory bowel disease (IBD)^1,2^. Studies in mouse models suggest that CD4^+^Foxp3^+^ regulatory T cells (Tregs) and macrophages are the key IL-10-producing cells that restrict intestinal inflammation^3–5^. However, the tissue-level context within which IL-10 exerts its anti-inflammatory effects, such as that in response to targeted TNF therapy, has not been explored. Here, we report that in human Crohn’s disease (CD) patients, a previously unreported population of CD4^-^CD8^-^FOXP3^-^EOMES^+^TCRαβ^+^ double negative T cells (DNTs) coordinate IL-10-mediated tissue resolution in response to anti-TNF monoclonal antibody therapy. These IL-10^+^EOMES^+^ DNTs migrate from the periphery to the inflamed tissue via CCL21-CCR7 and CXCL12–CXCR4 chemotaxis. In the inflamed mucosa, the IL-10^+^EOMES^+^ DNTs cluster within a highly specialized tertiary lymphoid structure that we termed aggregated lymphoid nodules (ALNs) where they instruct and initiate the efferocytosis program of nearby MerTK^+^ macrophages. This unique macrophage crosstalk is specific for DNTs and not observed for other T cells including CD4^+^FOXP3^+^ regulatory T cells. Significantly, this spatial organization is disrupted in CD patients who were refractory to anti-TNF treatment. These results define the spatial and cellular context within which IL-10 exerts its anti-inflammatory effects. As an emerging immune regulatory effector population, IL-10^+^ DNTs may have broader immune-regulatory functions in other chronic inflammatory diseases. The presence of IL-10^+^EOMES^+^ DNTs in peripheral blood and their relative abundance in treatment-responsive patients suggest that they can serve as useful biomarkers for evaluating therapeutic efficacy in response to anti-TNF therapy.

## Introduction

Tissue homeostasis is maintained through the elaborate crosstalk between pro- and anti-inflammatory cytokines and the local tissue environment. Mutations in IL-10 and its receptors cause early onset inflammatory bowel disease (IBD)^6,7^. Studies in mouse models implicate that Treg-produced IL-10 plays pivotal roles in preventing experimental IBD^8–10^. In addition, macrophage-derived IL-10 has been implicated to promote intestinal tissue repair in mouse IBD models^11^. These results led to the widely accepted view that Tregs and macrophages are critical cellular sources of IL-10 that promote intestinal homeostasis. Unlike mouse IBD models, human CD is influenced by more complex genetic and environmental factors. Human CD is also distinct from mouse experimental IBD in the anatomical regions affected. These factors led us to ask whether the function of IL-10 in human CD shared common regulatory mechanisms with those reported in mouse models. We also asked whether IL-10 may contribute to tissue resolution in response to treatment with biologics such as anti–tumor necrosis factor (anti-TNF) monoclonal antibodies^12,13^.

### ALNs are specialized spatial hubs that link IBD genetic risk to tissue resolution

Previous single-cell analysis suggests that a network of plasma cells, inflammatory monocytes/macrophages, T cells, and stromal cells might be critical for tissue resolution in response to anti-TNF therapy^14^. A recent study also revealed that changes in the myeloid and T cell compartments might impact anti-TNF treatment outcome^15^. To interrogate how IL-10 regulates intestinal inflammation and tissue resolution in unique cellular and spatial contexts, we performed Stereo-seq, scRNA-seq and multiplex immunohistochemistry (mIHC) of tissue biopsies from Crohn’s disease (CD) patients before and after anti-TNF monoclonal antibody treatment (Fig. 1a and Supplementary Table 1)^16^. Thirteen Stereo-seq samples (17 tissue sections) were analyzed across biologic-naïve (Untreated, UNT; n = 4), non-responders (NR, n = 5), and responders (R, n = 4) (Extended Data Fig. 1a–f). Unsupervised spatial clustering partitioned the inflamed mucosa into seven distinct domains: the muscularis mucosae (MM), lamina propria (LP), intestinal crypts (IC), small intestinal epithelium (SIE), colon epithelium (CE), intestinal ciliated epithelium (ICE), and aggregated lymphoid nodules (ALN) (Fig. 1b,c, Extended Data Fig. 1g and Supplementary Table 2). Domain identities were validated using canonical markers such as *EPCAM* (epithelium), *MYL9* (MM), and *OLFM4* (IC) (Extended Data Fig. 1h).

**Fig. 1.**
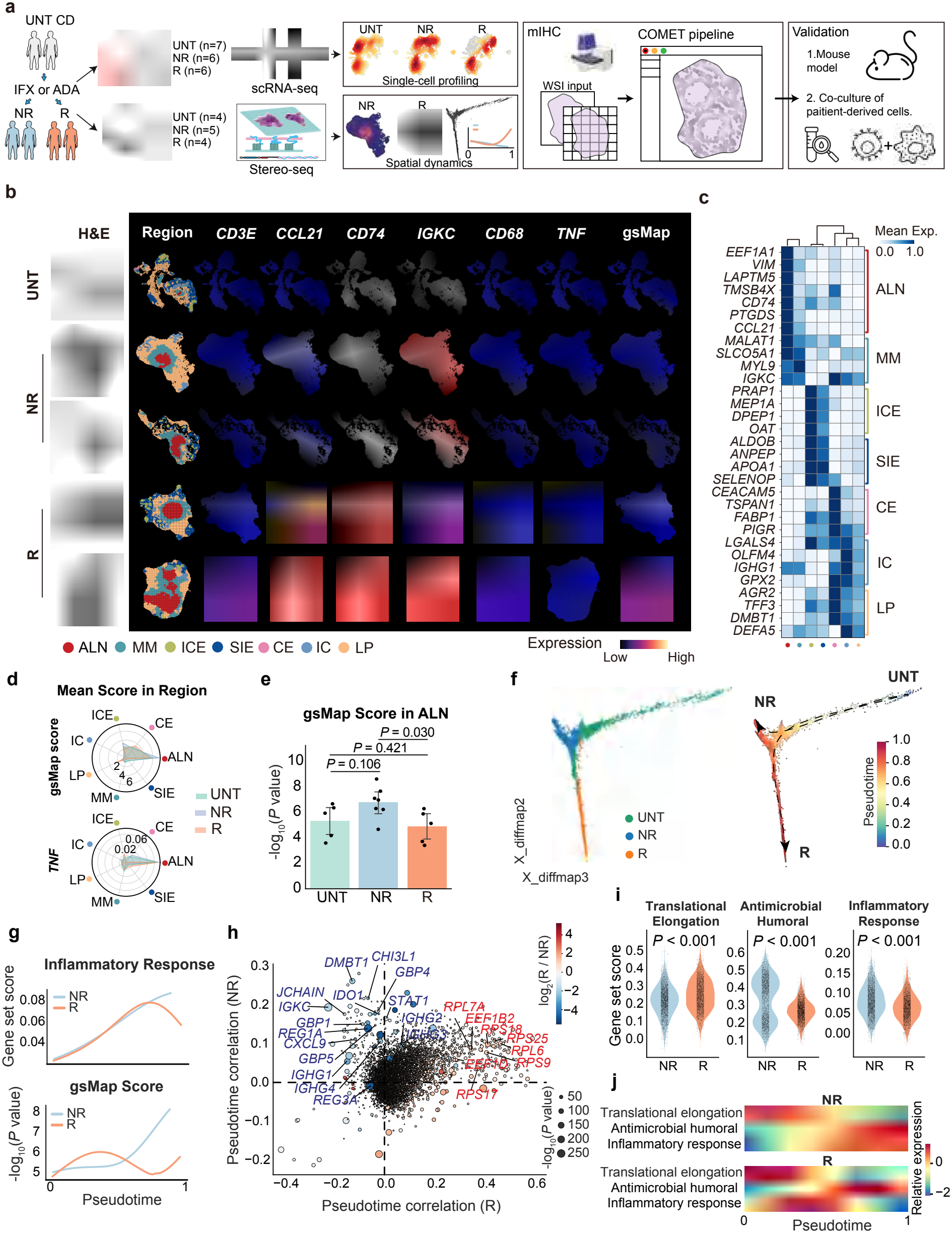
Association of the ALNs with IBD genetic risk and resolution of inflammation. **a**, Schematic of the experimental workflow. COMET: Combinatorial Marker Expression Typing. WSI: Whole slide image. **b**, Representative Stereo-seq spatial maps illustrating H&E staining, anatomical region annotations, and spatial expression of immune markers and gsMap genetic risk scores. Seven regions: aggregated lymphoid nodules (ALN), muscularis mucosae (MM), intestinal ciliated epithelium (ICE), small intestinal epithelium (SIE), colon epithelium (CE), intestinal crypt (IC), and lamina propria (LP). **c**, Heatmap displaying mean expression of marker genes for seven transcriptionally and anatomically distinct mucosal domains. **d**, Radar charts showing the mean gsMap genetic risk score (top) and *TNF* expression (bottom) across anatomical domains. Concentric circles indicate reference values for the respective score or expression scale. Shaded areas represent group means for UNT (green, n = 5), NR (blue, n = 7), and R (orange, n = 5) tissue sections. **e**, Quantitative comparison of gsMap risk scores within the ALN niches across clinical groups. Scores are defined as the −log_10_(gsMap *P* value). Data are presented as mean ± SEM. **f**, Spatial trajectory analysis (Palantir) rooted in UNT-ALNs and visualized using diffusion maps. **g**, Kinetics of inflammatory response pathway score and IBD-associated genetic burden (gsMap score) along the NR-ALN and R-ALN pseudotime trajectories. **h**, Scatter plot comparing Pearson correlation coefficients of gene expression dynamics along the R (x-axis) and NR (y-axis) pseudotime trajectories. Dot color indicates log_2_(R/NR) and dot size represents −log_10_(*P* value). **i**, Violin plots comparing translational elongation, antimicrobial humoral, and inflammatory response scores between NR- and R-ALNs. *P* values were determined by the two-sided unpaired Student’s t-test. **j**, Heatmaps illustrating the relative expression of translational elongation, antimicrobial humoral, and inflammatory response scores along the pseudotime gradient.

While immune cell infiltration was broadly detected throughout the inflamed tissues, we observed spatially concentrated immune aggregates demarcated by *CCL21* and *CD74* expression within the structured ALNs (Fig. 1b,c). Interestingly, *CXCL13, LTB*, and *BCL6* expression was also prominent in the ALNs, suggesting that they are a specialized form of tertiary lymphoid structures (TLS) within the inflamed mucosae (Extended Data Fig. 2a). Projection of IBD-associated genetic risk signals via gsMap revealed that the ALNs were the primary spatial loci of IBD susceptibility as defined by elevated expression of *HLA-DRA, ERAP2, CCR7*, and *BACH2* (Fig. 1b,d and Extended Data Fig. 2a-c)^17–21^. *TNF* expression also peaked within these structures (Fig. 1b,d, and Extended Data Fig. 2d), suggesting that the ALNs are signaling hubs of inflammation. Notably, gsMap-defined IBD risk scores were significantly attenuated in responder ALNs (R-ALNs) compared to non-responder ALNs (NR-ALNs) (Fig. 1e). By contrast, other tissue domains did not exhibit significant differential gene expression (Extended Data Fig. 2e). These results implicate the ALNs as specialized immunoregulatory TLS that link IBD genetic susceptibility to inflammatory signaling in response to anti-TNF treatment.

### Bifurcated molecular trajectories in ALN niches define tissue resolution

Pseudotime analysis revealed that the R-ALNs and NR-ALNs exhibited divergent and bifurcated developmental trajectories (Fig. 1f and Extended Data Fig. 3a,b). For example, while *TNF* and *TNFRSF1A* expression was similar along both the R and NR trajectories, the immunomodulatory receptor *TNFRSF1B* was more strongly induced in the R trajectory (Extended Data Fig. 3c). Consistent with resolution of inflammation and reduced IBD risk scores in responders, the expression of *STAT1* and *HLA-DRA* were also reduced along the R-ALN trajectory but remained elevated in the NR trajectory (Fig. 1g and Extended Data Fig. 3c).

In addition, the R-ALNs were also characterized by increased expression of ribosomal proteins (*RPL6, RPL7A, RPS9*) and translation elongation factors (*EEF1B2, EEF1D*) (Fig. 1h–j and Extended Data Fig. 3d,e). Markers of lymphoid homeostasis (*CCL21, CXCL14*), T-cell stemness (*TCF7, LEF1, BCL11B, LCK, LTB*), and epithelial structural components (*SEPTIN9, VIM*) were also differentially increased in R-ALNs (Extended Data Fig. 3d,e). Thus, the R-ALN gene signature is consistent with metabolic rejuvenation and biosynthetic recovery. In contrast, the NR trajectory was marked by persistent tissue injury and immune activation, since immunoglobulin genes (*IGKC, JCHAIN*), antimicrobial peptides (*REG1A, REG3A*), interferon-stimulated genes (*STAT1, GBP* family*, IDO1*) were significantly elevated (Fig. 1h–j and Extended Data Fig. 3d,f). Moreover, antimicrobial and inflammatory scores were preferentially increased along the NR trajectory but decreased in the R-ALNs (Extended Data Fig. 3g,h). Hence, the R-ALNs transitioned towards tissue resolution while the NR-ALNs remained trapped in a pathological state. We therefore postulated that the ALN functions as gatekeeper to dictate divergent trajectories toward tissue resolution versus persistent inflammation in responders and non-responders, respectively.

### IL10⁺EOMES^+^ DNTs drive remodeling of R-ALNs

To examine whether IL-10 signaling might influence the formation of the ALNs, we performed scRNA-seq on 19 mucosal samples (UNT, n = 7; NR, n = 6; R, n = 6) (Fig. 2a, Extended Data Fig. 4 and Supplementary Table 3). Mapping the 60 identified cell types onto the spatial coordinates and spatial dynamic analysis revealed distinct shifts in immune cell populations between R-ALNs and NR-ALNs (Extended Data Fig. 5a,b). For instance, while germinal center B cells (GC B), mature plasma cells (mature PC), and *TNF*^+^ macrophages (*TNF*^+^ Macro) were decreased in the R-ALNs, they were elevated in the NR-ALNs (Fig. 2b). Importantly, we identified a rare, transcriptionally distinct and previously unreported *IL10*⁺CD4⁻CD8⁻*EOMES*^+^ T cell population (*IL10*⁺*EOMES*^+^ DNTs) that was preferentially enriched in the R-ALNs (Fig. 2b,c and Extended Data Fig. 5c). These DNTs expressed the αβTCR but lacked markers of Tregs, γδ T cells, or innate-like T cells (Fig. 2d and Extended Data Fig. 6a). Their transcriptome was further defined by immune transcriptional regulators (*EOMES, AFF3, RUNX2, BACH2*), immune checkpoint molecules (*CTLA4, TIGIT*), tissue-homing receptors (*S1PR4, PECAM1, GPR183*), effector molecules (*GZMK*), and antigen-presentation (*HLA-DRA*) (Extended Data Fig. 6a). Although the DNTs were not highlighted in previous studies, re-analysis of published CD datasets confirmed that they were indeed present in other independent IBD cohorts (Fig. 2e,f and Extended Data Fig. 6a–c)^15,22,23^. We suspect that these DNTs were ignored by others due to their scarcity.

**Fig. 2.**
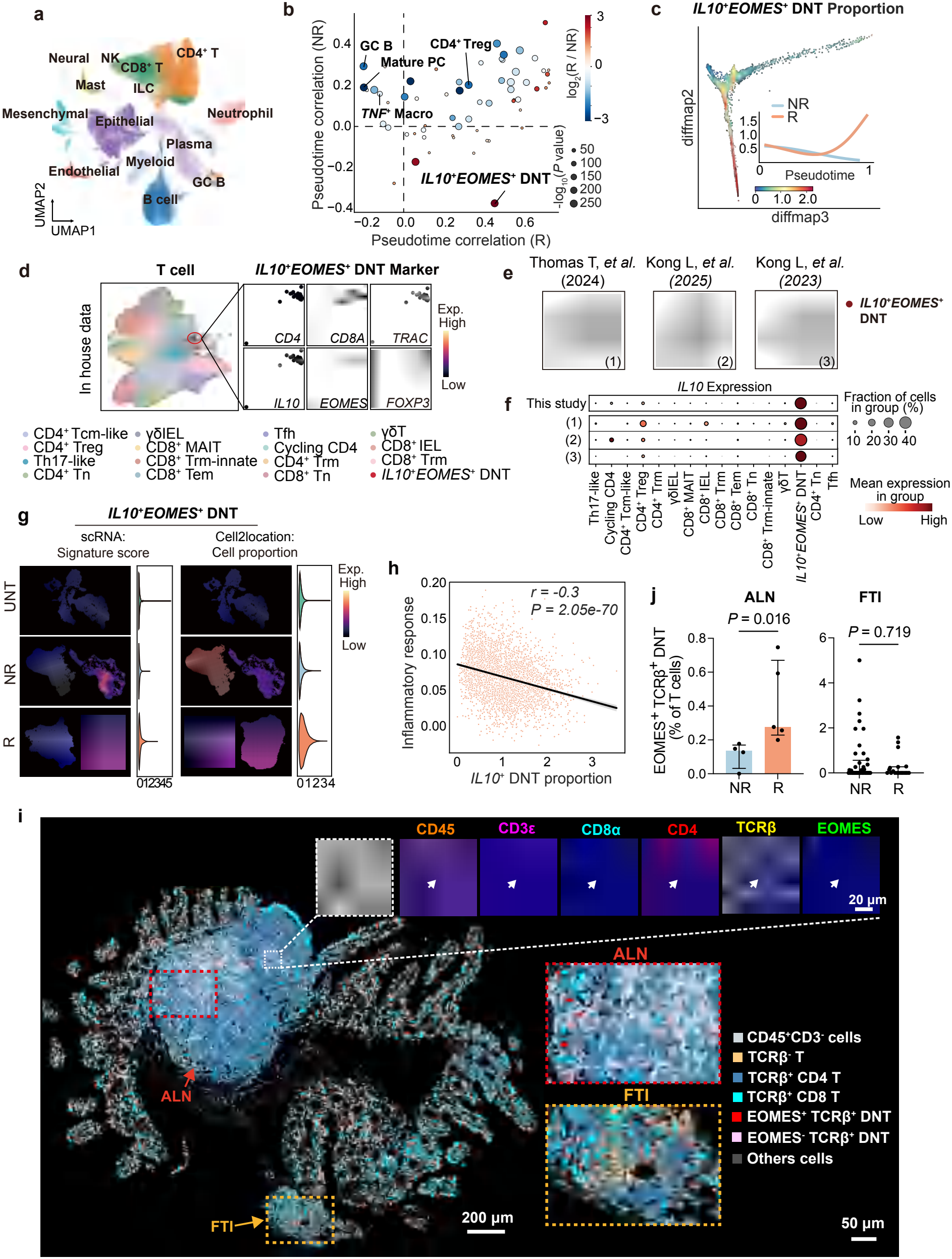
*IL10^+^EOMES^+^* DNTs drive resolution and homeostatic transformation of ALNs. **a**, UMAP visualization of 108,666 single-cell transcriptomes from 19 CD mucosal samples (UNT, n = 7; NR, n = 6; R, n = 6). **b**, Scatter plot showing Pearson correlation (r) between cell type proportions and pseudotime trajectories in R-ALNs and NR-ALNs. Dot color represents fold change (R vs. NR) and size indicates significance −log_10_(*P* value). **c**, Spatial diffusion maps of *IL10^+^EOMES^+^* DNTs along the NR-ALN and R-ALN pseudotime trajectories, with kinetics shown in the inset. **d**, Sub-clustering of the T cell compartment (left) and feature plots (right) confirming the identity of *IL10^+^EOMES^+^* DNTs. **e,** UMAP projections of T cells from three independent external CD scRNA-seq datasets, with *IL10*⁺*EOMES*⁺ DNTs highlighted. **f**, Dotplots showing *IL10* expression of *IL10*^+^*EOMES*^+^ DNTs in this study and three independent external CD single-cell datasets. **g**, Cell2location spatial deconvolution mapping of the *IL10^+^EOMES^+^* DNT signature score (left) and estimated cell proportion (right) across UNT (n = 5), NR (n = 7), and R (n = 5) tissue sections. **h**, Pearson correlation between *IL10^+^EOMES^+^* DNT proportion and local inflammatory response score across ALN spots from Stereo-seq data. **i**, Representative mIHC images showing cellular composition and spatial architecture of intestinal biopsies. Main panel: cell segmentation mask color-coded by phenotypes as indicated on the left. Upper insets: high-magnification images confirming EOMES⁺TCRβ⁺ DNT identity (white arrows) by CD45 (orange), CD3ε (magenta), CD8α (cyan), CD4 (red), TCRβ (yellow), EOMES (green), and DAPI (blue). FTI: focal T cell infiltration. **j**, Frequency of EOMES⁺TCRβ⁺ DNTs (percentage of total T cells) within the ALN (R, 5 regions from 4 patients; NR, 4 regions from 3 patients) and FTI (R, 18 regions from 5 patients; NR, 40 regions from 7 patients). *P* values were determined by the two-sided Wilcoxon rank-sum test. Data are presented as median with IQR.

Spatial mapping with Cell2location confirmed that *IL10*⁺*EOMES*^+^ DNTs were specifically enriched both in proportion and transcriptional signature in the R-ALNs (Fig. 2g). Strikingly, *IL10* expression in DNTs was significantly higher than *FOXP3*⁺ Tregs (Fig. 2f). Notably, the abundance of *IL10^+^EOMES^+^* DNTs negatively correlated with inflammatory scores (Fig. 2h). In contrast, the frequency of *CD4*^+^ Tregs and *FOXP3* expression unexpectedly declined along the R-ALN trajectory (Extended Data Fig. 6d,e). Furthermore, *CD4*^+^ Tregs showed no significant correlation with local inflammatory scores (Extended Data Fig. 6f). Hence, *IL10^+^EOMES^+^* DNTs in the R-ALNs exhibited stronger association with resolution of inflammation than Tregs.

We next used *in situ* mIHC to verify the presence of DNTs in the ALNs. Because IL-10 is a secreted cytokine, we used the transcription factor EOMES and TCRβ as markers to identify the DNTs in the inflamed tissues. To assist detection of these rare cells, we developed a customized pipeline called COMET (Combinatorial Marker Expression Typing) that integrates Nimbus and Cellpose-SAM for high-resolution spatial segmentation (Extended Data Fig. 7). We identified two T cell-rich niches: the first one corresponds to the ALN found by Stereo-seq, and a second “focal T cell infiltrate” (FTI) region that was located near the epithelial layer (Extended Data Fig. 8a). Interestingly, we found that the R-ALNs and NR-ALNs were larger in size than those in the UNT samples while the FTI remained uniform in size (Extended Data Fig. 8b), suggesting that the ALNs were expanded in response to anti-TNF treatment. Spatial mapping by COMET revealed that EOMES⁺TCRβ⁺ DNTs were selectively enriched within the R-ALNs but not the FTIs (Fig. 2i-j and Extended Data Fig. 8c). Unlike EOMES⁺TCRβ⁺ DNTs, other T cell subsets were not preferentially enriched in the ALNs or FTIs (Extended Data Fig. 8d-e). These results suggest that EOMES⁺TCRβ⁺ DNTs in the ALNs are critical mediators of tissue resolution.

### Recruitment of IL10^+^EOMES^+^ DNTs to the ALNs via CXCR4–CXCL12 chemotaxis

Because *IL10^+^EOMES^+^* DNTs were not highly proliferative (Extended Data Fig. 4i), we speculated that they might have originated from the periphery and later recruited to the inflamed intestinal tissue. To investigate this possibility, we performed scRNA-seq on patients’ peripheral blood mononuclear cells (PBMCs) (UNT: n=8, NR: n=11, R: n=6). Indeed, a distinct population of *IL10*^+^ DNTs was detected in the PBMCs of CD patients (Fig. 3a-b, Extended Data Fig. 9a).

**Fig. 3.**
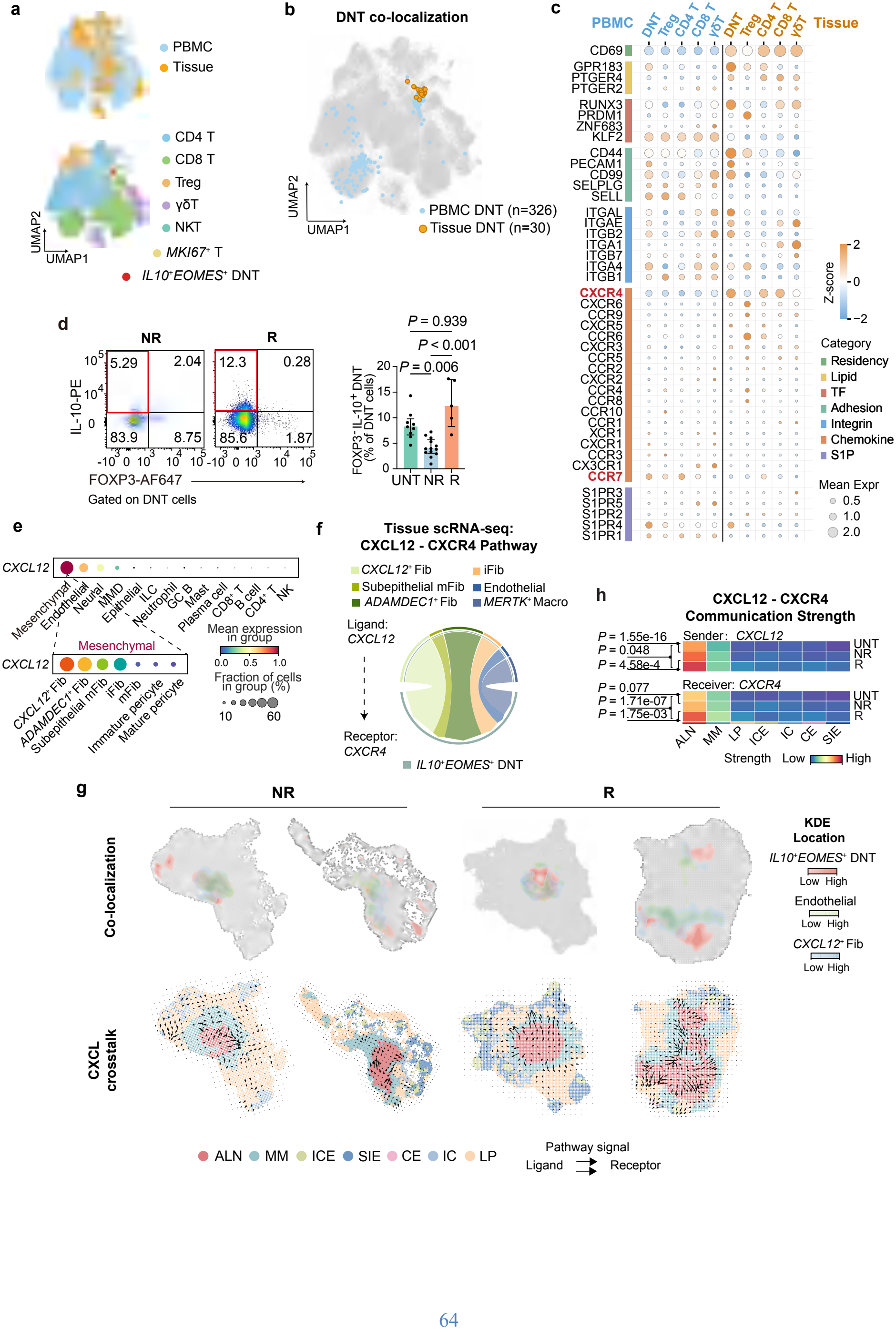
Recruitment of *IL10*^+^*EOMES*^+^ DNTs to ALNs via CCL21-CCR7 and CXCL12–CXCR4 chemotaxis. **a,** UMAP visualization of T cells from PBMC and intestinal tissue samples, colored by compartment (top) and cell lineage (bottom). **b,** UMAP projection of *IL10^+^EOMES^+^* DNT cells from PBMC (n = 326) and tissue (n = 30), showing co-localization of cells across compartments. **c,** Heatmap of Z-score normalized expression of genes related to tissue residency, lipid receptor signaling, transcription factors, adhesion, integrins, chemokine receptors, and S1P receptors across T cell subsets from PBMC and tissue compartments, derived from scRNA-seq data. **d,** Representative flow cytometry plots (left) and quantification (right) of the FOXP3−IL-10+ DNT subset as a proportion of total DNT cells across clinical groups. **e,** Dot plots showing *CXCL12* expression across major cell lineages (top) and mesenchymal sub-clusters (bottom). Fib: Fibroblast. mFib: Myofibroblast. iFib: Inflammatory fibroblast. MMD: monocytes/macrophages/DC. **f,** Chord diagram illustrating the inferred CXCL12–CXCR4 signaling network between *IL10^+^EOMES^+^* DNTs and the indicated interacting cell partners, derived from scRNA-seq data. **g,** Spatial co-localization of *IL10^+^EOMES^+^* DNTs, *CXCL12*^+^ fibroblasts and endothelial cells by kernel density estimation (KDE; top) and vector maps of *CXCL* crosstalk signaling (bottom, computed at bin50 resolution) in tissue sections. **h,** Heatmaps showing *CXCL12* sender and *CXCR4* receiver communication strength across seven anatomical domains and clinical groups, inferred from Stereo-seq data. *P* values were determined by the two-sided Wilcoxon rank-sum test.

Comparison of the transcriptome of tissue and peripheral *IL10^+^* DNTs revealed remarkable similarity in their gene signatures including the expression of *EOMES* and *GZMK* (Extended Data Fig. 9b-c). However, distinct features were also found in *IL10*^+^*EOMES*^+^ DNTs from the two locations. For example, markers associated with lymphocyte migration and extravasation such as *SELL* (CD62L) and *SELPLG* (PSGL-1) were differentially expressed in peripheral *IL10*^+^*EOMES*^+^ DNTs, while markers linked to diapedesis such as *CD44* and *PECAM1* were elevated in tissue-resident *IL10^+^EOMES^+^* DNTs (Fig. 3c, Extended Data Fig. 9d). These results suggest that *IL10^+^EOMES^+^* DNTs were recruited from the periphery to the inflamed mucosa. In support of this model, pseudotime analysis revealed that tissue-resident *IL10*^+^*EOMES*^+^ DNTs had significantly higher pseudotime scores than their peripheral counterparts (Extended Data Fig. 9e-f). Hence, peripheral DNTs likely underwent further functional differentiation upon recruitment to the inflamed mucosa.

Peripheral *IL10*^+^*EOMES*^+^ DNTs expressed the chemokine receptor CCR7 (Fig. 3c), whose ligand CCL21 was strongly expressed in the ALN (Fig. 1b-c). This suggests that CCR7-CCL21 chemotaxis is crucial for DNTs recruitment from the periphery to the inflamed tissue. In support of this model, we confirmed the presence of IL-10^+^CD3^+^FOXP3^-^CD4^-^CD8^-^ DNTs in patients’ PBMCs by flow cytometry (Fig. 3d). Moreover, these peripheral DNTs were present in higher numbers in the responders compared to non-responders (Fig. 3d). This selective increase of peripheral DNTs in responders might contribute to their enrichment in the inflamed tissue.

In contrast to peripheral DNTs, tissue-resident *IL10*^+^*EOMES*^+^ DNTs downregulated *CCR7* but increased *CXCR4* expression (Fig. 3c). This suggests that in addition to CCR7-CCL21 chemotaxis, CXCR4 might further facilitate organization of DNTs in the ALNs. To test this model, we first confirmed CXCR4 protein expression on tissue-resident DNTs by mIHC (Extended Data Fig. 10a). The *CXCR4* ligand *CXCL12* was prominently expressed by stromal fibroblasts (Fig. 3e). Accordingly, CellChat analysis showed that CXCL12–CXCR4 was the strongest chemotactic signal among all inferred interactions between tissue-resident *IL10*^+^*EOMES*^+^ DNTs and stromal fibroblasts (Fig. 3f and Extended Data Fig. 10b). Spatial transcriptomic analysis further confirmed *CXCL12–CXCR4* interaction as the most robust interaction within the ALNs (Extended Data Fig. 10c). Importantly, *CXCL12* and *CXCR4* expression increased along the R-ALN trajectory but decreased in the NR-ALN (Extended Data Fig. 10d). Furthermore, *CXCL12*^+^ fibroblasts (*CXCL12*^+^ Fib)/endothelial cells and *IL10^+^EOMES^+^* DNTs were located in close proximity with each other and exhibited the strongest CXCL chemotaxis signals in the responders compared to non-responders (Fig. 3g-h, top and Extended Data Fig. 10e). Collectively, these results suggest that while CCR7-CCL21 chemotaxis initiates DNTs recruitment from the periphery, CXCR4-CXCL12 chemotaxis is responsible for the accumulation of DNTs in the ALNs.

### DNTs and MerTK^+^ macrophage crosstalk in the inflamed mucosa

Having established their origin, we next examined the cellular target(s) with which *IL10^+^EOMES^+^* DNTs interact. Consistent with the ALNs being a critical signaling hub for IL-10, *IL10RA* and *IL10RB* expression were restricted to the ALNs (Extended Data Fig. 11a,b). In addition, IL-10 pathway activity was specifically increased along the R-ALN but not the NR-ALN trajectory (Fig. 4a). Cytosignal analysis further confirmed that *IL10*–*IL10RA*/*IL10RB* interaction was the strongest in the R-ALNs (Fig. 4b,c). Within the ALN, we found that *IL10RA* and *IL10RB* were predominantly expressed by *IL10^+^EOMES^+^* DNTs, CD4^+^ Tregs, and monocytes/macrophages/DCs (MMDs) (Fig. 4d). Global communication analysis identified *IL10^+^EOMES^+^* DNT to MMD as the most dominant IL-10 signaling node within the ALNs (Extended Data Fig. 11c). In contrast, IL-10-mediated cell-cell communication was not detected between Tregs and MMDs (Extended Data Fig. 11c). We therefore conclude that MMDs were the major sensors of DNT-derived IL-10 in the ALNs.

**Fig. 4.**
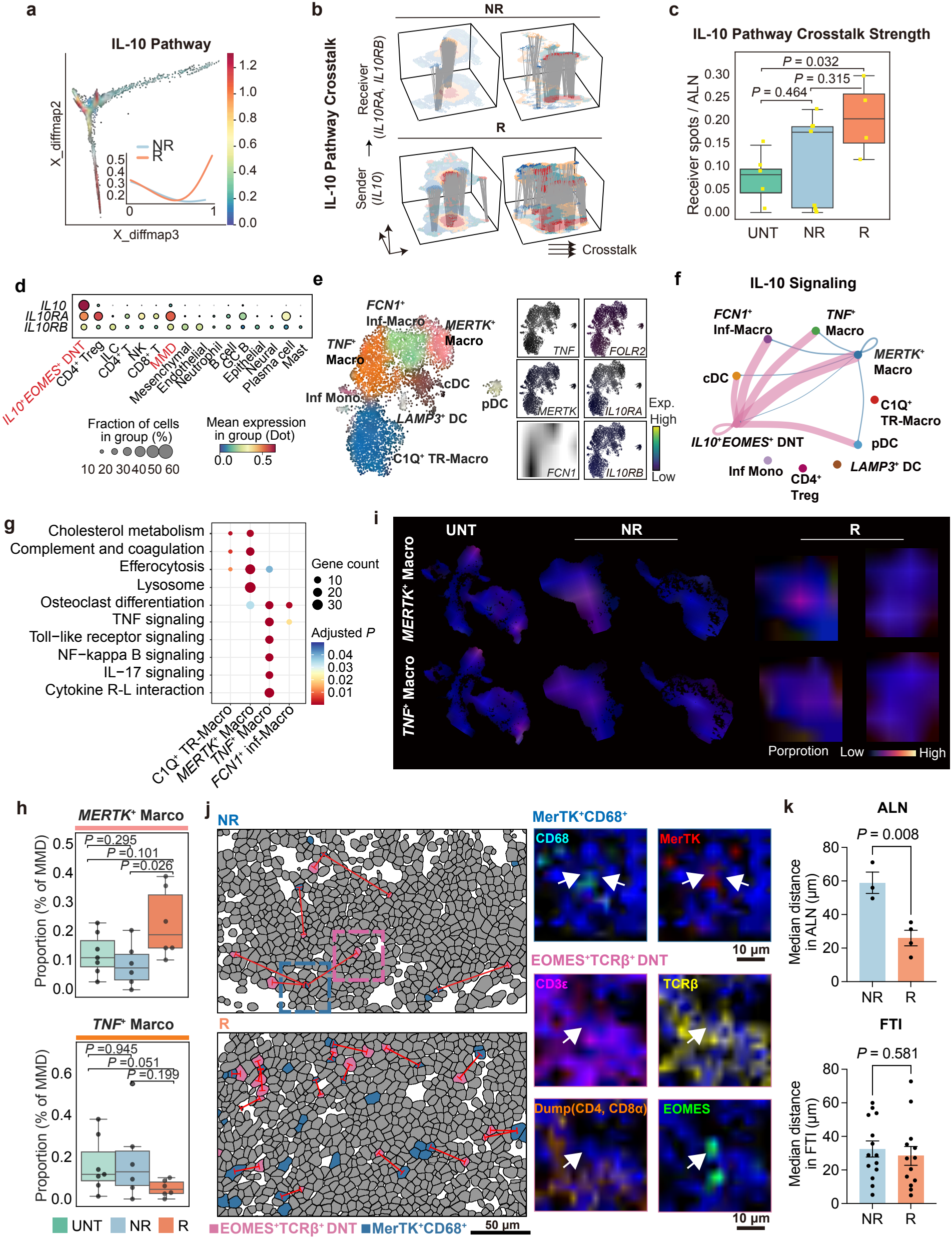
*IL10*^+^*EOMES*^+^ DNTs promotes MerTK⁺ macrophage functional polarization during tissue resolution. **a,** Spatial diffusion maps of IL-10 pathway score along NR-ALN and R-ALN pseudotime trajectories, with kinetics shown in the inset. **b-c,** 3D visualization (b) and quantification (c) of spatial ligand-receptor crosstalk between *IL10* (sender, bottom) and *IL10RA/B* (receiver, top) in representative tissue sections. *P* values were determined by the two-sided Wilcoxon rank-sum test. Data are presented as median with IQR. **d,** Dot plot of *IL10, IL10RA*, and *IL10RB* expression across major mucosal cell lineages in scRNA-seq analysis. **e,** UMAP sub-clustering of the MMD compartment (left) and feature plots of lineage markers and IL-10 receptors (*IL10RA, IL10RB*) expression. **f,** Chord diagram illustrating the specific IL-10 signaling network between *IL10^+^EOMES^+^* DNTs and MMD subsets. **g,** Dot plot showing enriched pathways across indicated macrophage subclusters. **h,** Proportion of *MERTK*⁺ pro-resolution and *TNF*⁺ inflammatory macrophages within the MMD compartment across three cohorts. *P* values were determined by the two-sided Wilcoxon rank-sum test. Data are presented as median with IQR. **i,** Spatial maps showing the proportion and distribution of *MERTK*^+^ pro-resolution macrophages and *TNF*^+^ inflammatory macrophages across clinical groups. **j,** Nearest-neighbor distance maps (left) and representative mIHC images (right) after application of cell segmentation masking. The spatial proximity between each EOMES⁺TCRβ⁺ DNT (pink) and its nearest MerTK⁺CD68⁺ macrophage (blue) within the ALNs of NR and R tissue sections was highlighted by the red lines. **k,** Median nearest-neighbor distance between EOMES⁺TCRβ⁺ DNTs and MerTK⁺CD68⁺ macrophages within the ALNs and FTIs (NR, 14 regions from 4 patients; R, 13 regions from 3 patients). One NR-ALN region was excluded from analysis due to the absence of detectable MerTK⁺CD68⁺ macrophages. *P* values were determined by the two-sided unpaired Student’s t-test. Data are presented as mean ± SEM.

Within the MMDs, IL-10 receptors (*IL10RA/RB*) were broadly expressed across three distinct subsets, the *MERTK*⁺, *FCN1*⁺ Inf-Macro and *TNF*⁺ macrophages (Fig. 4e). Among these subsets, *MERTK*⁺ macrophages showed the strongest IL-10 signaling crosstalk with *IL10^+^EOMES^+^* DNTs (Fig. 4f and Extended Data Fig. 11c). The *MERTK*⁺ macrophages, which exhibited the highest efferocytosis and lysosome pathway activities (Fig. 4g), were significantly enriched in responders (Fig. 4h). Moreover, *FCN1*⁺ Inf-Macro and to a lesser extent *TNF*⁺ macrophages were reduced in the responders (Fig. 4h and Extended Data Fig. 12a). This skewed macrophage differentiation towards efferocytosis in treatment-responsive patients was also observed in another independent IBD cohort (Extended Data Fig. 12b,c)^15^, suggesting that it is a critical event that promotes treatment-induced tissue repair.

When comparing the gene expression profile of MMDs, we noticed that *MERTK*⁺ and *TNF*⁺ macrophages exhibited extensive transcriptomic remodeling. This reprogramming was marked by a shift from IFN-driven inflammatory program (*GBP1, STAT1, CXCL2, ISG15, CXCL9*) towards a pro-resolution efferocytotic program (*MERTK, CD36, CD163L1, STAB1, AXL*) in the responders (Extended Data Fig. 12d-e and Supplementary Table 4). Consistent with increased apoptotic cell clearance and tissue repair^24–26^, *MERTK*^+^ macrophages and efferocytosis gene expression were strongly correlated in the R-ALNs (Extended Data Fig. 12f). Single cell analysis revealed that *MERTK*⁺ macrophages but not *TNF*⁺ macrophages were enriched in the ALNs (Fig. 4i), an observation that we confirmed by mIHC (Extended Data Fig. 13a,b). Furthermore, MerTK signal intensity and local T cell density showed positive correlation only in the R-ALNs (r = 0.39) but not NR-ALNs (r = 0.09) (Extended Data Fig. 13c). Collectively, these results strongly implicate MerTK^+^ macrophages rather than *TNF*⁺ macrophages as the major cellular targets of *IL10^+^EOMES^+^* DNT signaling in the ALNs.

Our model predicts that the DNTs and MerTK^+^ macrophages would be in close proximity to each other within the ALNs. We therefore employed mIHC to measure the physical distance between DNTs and MerTK^+^ macrophages (Fig. 4j and Extended Data Fig. 13b,d). Indeed, we found that the median distance between EOMES^+^TCRαβ^+^ DNTs and the nearest MerTK^+^CD68^+^ macrophages was significantly shorter in the R-ALNs than in the NR-ALNs (R: 26.00 μm vs. NR: 58.91 μm; *P* = 0.008) (Fig. 4k). By contrast, DNTs and MerTK^+^ macrophages in the FTIs showed no significant difference in proximity between responders and non-responders *(P* = 0.581) (Fig. 4k). To further verify the significance of this association, we performed spatial point pattern analysis using the cross-type pair-correlation function gᵢⱼ(r) and cross-Ripley’s Lᵢⱼ(r) (Extended Data Fig. 13e) ^27–29^. We found that strong clustering behavior around MerTK^+^ macrophages was uniquely detected with EOMES^+^TCRβ^+^DNTs but not other T cells (Extended Data Fig. 13f-g). Moreover, this clustering behavior was only found in the responders (Extended Data Fig. 13f-g). Random labeling permutation tests further confirmed that this spatial association was neither random nor detected with other TCRβ^+^ T cells (*P* = 0.005; Extended Data Fig. 13h). Since this EOMES^+^TCRβ^+^DNT–MerTK^+^ macrophage spatial association was not observed in non-responders (*P* = 0.170; Extended Data Fig. 13h), these results strongly implicate that physical coupling between IL-10⁺EOMES^+^ DNTs and MerTK⁺ macrophages within the ALNs facilitates efferocytosis during tissue repair and that disruption of this interaction underlies the failure to initiate wound healing in non-responders.

### IL-10^+^ TCRαβ DNTs promote efferocytotic macrophage polarization

Our results suggest that IL-10 produced by DNTs, but not Tregs or macrophages, are critical in initiation of macrophage efferocytosis during intestinal wound healing. To test this hypothesis, we first examined whether T cell-derived IL-10 played non-redundant roles in intestinal inflammation. To this end, we adoptively transferred naïve CD4^+^ T cells (WT or *Il10*^−/−^) into *Rag1*^−/−^ immunodeficient mice (Fig. 5a). Colitis-associated phenotypes developed about 3 weeks after T cell transfer as marked by gradual body weight loss (Extended Data Fig. 14a). Importantly, mice receiving *Il10*^−/−^ T cells developed significantly more severe colitis than those who received wild type T cells (Extended Data Fig. 14a–c). scRNA-seq revealed that in mice receiving *Il10*^-/-^ T cells, there was a compensatory increase in host MMDs-derived *Il10* (Fig. 5a, Extended Data Fig. 14d–f, Supplementary Table 5 and Supplementary Table 6). Thus, T cell-derived IL-10 is essential for restriction of intestinal inflammation. Moreover, efferocytosis genes (e.g., *Timd4, Cd36, Rubcn, Dnm1, Tiam1*) was suppressed while inflammatory genes were induced in *MerTK*^+^ macrophages in the absence of T cell-derived IL-10 (Fig. 5b-d). However, inflammatory response was not increased in *Tnf*^+^ macrophages, as *Nos2, Ccl3*, and *Ccl4* were decreased rather than increased in mice receiving *Il10*^−/−^ T cells (Fig. 5d). These results indicate that T cell-derived IL-10 is indispensable for functional differentiation of efferocytotic *Mertk*^+^ macrophages.

**Fig. 5.**
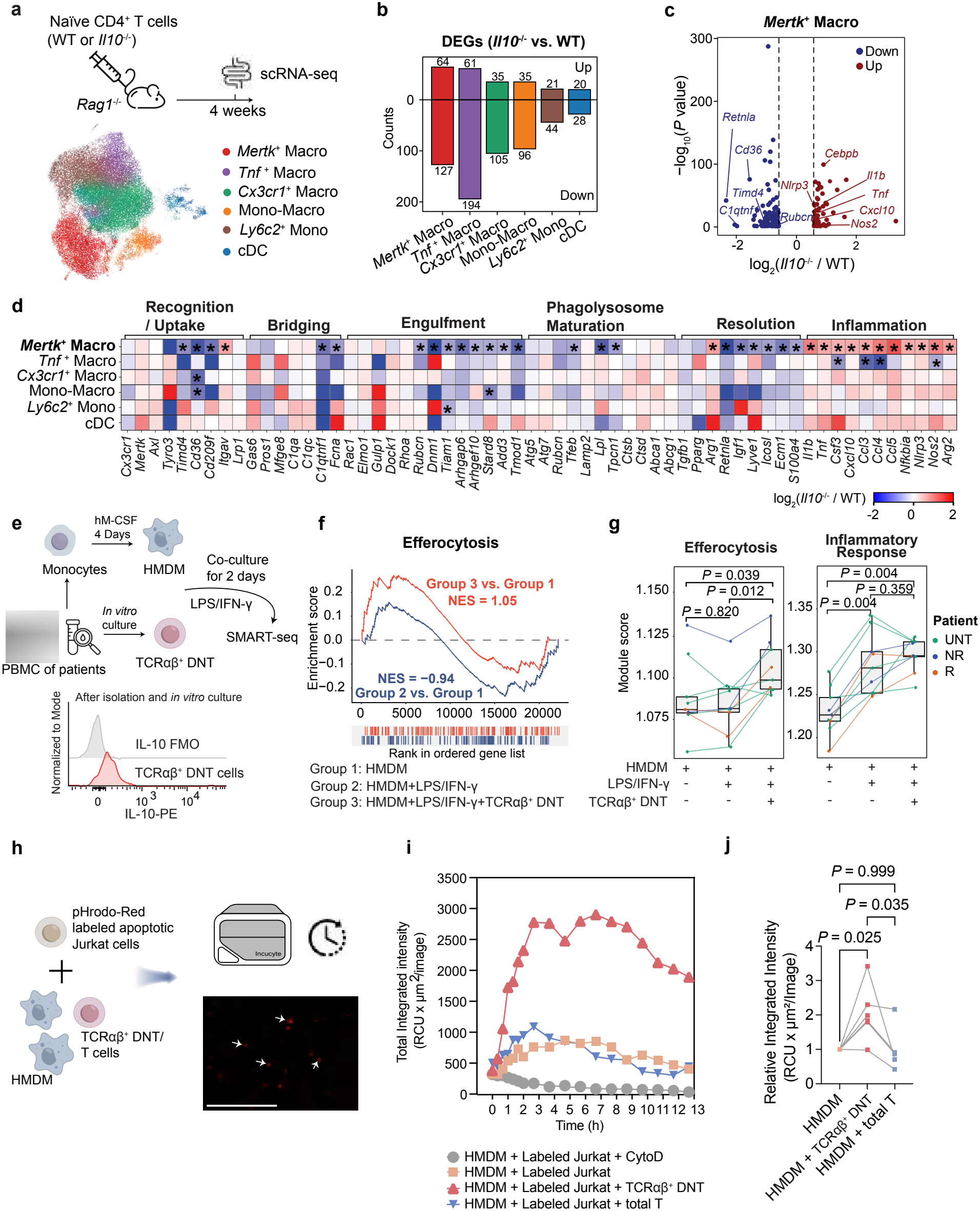
Direct induction of macrophage efferocytosis by IL-10+ DNTs. **a**, Schematic of the adoptive T cell transfer colitis model (WT, n = 6; *Il10*^−/−^, n = 6) and UMAP visualization of the mucosal MMD subsets (bottom). **b**, Number of DEGs between *Il10*^−/−^ and WT groups across MMD subsets. **c** Volcano plot showing DEGs in *Mertk*^+^ macrophages between *Il10*^−/−^ and WT groups. **d,** Heatmap displaying the log_2_ fold change of genes involved in sequential stages of efferocytosis and inflammation across MMD subclusters in *Il10*^−/−^ vs. WT mice. *P* values for (b), (c), and (d) were determined by the two-sided Wilcoxon rank-sum test. \**P* < 0.05. **e,** Schematic of the *in vitro* co-culture system using primary TCRαβ⁺ DNTs and human monocyte-derived macrophages (HMDMs) isolated from CD patients (top). Flow cytometry confirmed IL-10 expression in purified TCRαβ⁺ DNT cells (bottom). **f,** GSEA plot for the efferocytosis gene signature. NES, normalized enrichment score. **g,** Module scores for efferocytosis and inflammatory response gene sets in HMDMs across three culture conditions as indicated. Individual data points represent patient-derived samples (UNT, n = 5; NR, n = 2; R, n = 2), color-coded by group. *P* values were determined by the Wilcoxon signed-rank test comparing culture conditions across all patient samples. Data are presented as median with IQR. **h,** Schematic of the *in vitro* efferocytosis assay. pHrodo-Red-labeled apoptotic Jurkat cells were co-cultured with HMDMs in the presence or absence of TCRαβ⁺ DNTs or total T cells, and phagocytic uptake was monitored by Incucyte live-cell imaging. **i,** Time-course quantification of total integrated fluorescence intensity (RCU × μm²/image) over 13 hours across four conditions. **j,** Relative integrated fluorescence intensity at the individual maximum uptake time point across conditions. Since samples were matched, statistical significance was determined by mixed-effects analysis followed by Tukey’s multiple comparisons test.

To directly test whether IL-10^+^ DNTs are necessary and sufficient to stimulate pro-resolution macrophage differentiation, we isolated primary IL-10^+^TCRαβ^+^ DNTs from CD patients and co-cultured them with human monocyte-derived macrophages (HMDMs) from the same donor (Fig. 5e and Extended Data Fig. 15a). To mimic the intestinal inflammatory milieu, we stimulated HMDMs with LPS and IFNγ. Gene set enrichment analysis (GSEA) confirmed that efferocytosis was suppressed in response to LPS and IFNγ (NES = −0.94) (Fig. 5f). Strikingly, co-culture with IL-10^+^TCRαβ^+^ DNTs effectively relieved this inhibition (NES = 1.05) (Fig. 5f), leading to increased expression of efferocytosis genes (Fig. 5g, Supplementary Table 7 and Supplementary Data 1). To further validate the functional activation of efferocytosis, we used pHrodo to monitor phagocytosis of apoptotic cells by HMDMs (Fig. 5h, Supplementary Table 8). In agreement with our model, co-culture with IL-10^+^TCRαβ^+^ DNTs, but not total T cells, significantly increased the efferocytotic activity of HMDMs (Fig. 5i-j). Taken together, these findings show that *IL10^+^EOMES^+^*TCRαβ^+^ DNTs are necessary and sufficient to initiate MerTK⁺ macrophage efferocytosis, a function that is critical for removal of injured cellular debris during tissue resolution in response to anti-TNF therapy (Extended Data Fig. 16)^30^.

## Discussion

Recent studies using single-cell analyses indicate that dynamic cellular interactions between T cells, myeloid cells, B cells, and stromal cells are important in tissue resolution in response to treatment with TNF targeted biologics^14,15,23,31^. However, the spatial/temporal relationship of these cellular interactions and the cytokine network that initiate this reaction were not defined. In this study, we identified the ALN as a unique spatial niche that initiates the tissue healing process. A central player in this coordinated reaction is the *IL10^+^EOMES^+^*TCRαβ^+^ DNT. The results reported here and those from recent literature indicate that the DNTs are emerging immune regulators whose transcriptional profile and effector functions are both heterogeneous and diverse^32,33^. In the context of human IBD, their high *IL10* expression, physical proximity with MerTK^+^ macrophages, and ability to induce macrophage phagocytosis strongly implicate the *IL10^+^EOMES^+^*TCRαβ^+^ DNTs as the critical immune effectors through which IL-10 exerts its anti-inflammatory effects. This is in contrast to previous mouse studies, which suggest that IL-10 acts through conventional FOXP3⁺ regulatory T cells (Tregs) and/or macrophages to restrict intestinal inflammation^10,34–36^. While Tregs may participate in other ways to limit intestinal inflammation, *IL10^+^EOMES^+^*TCRαβ^+^ DNTs are the key effectors that initiate macrophage efferocytosis during wound healing.

Our findings raise several questions that warrant further investigation. For example, what are the metabolic and mechanical cues that trigger the assembly of the ALNs during wound healing? The precise ontogeny of the DNTs and whether their presence is generalizable to other targeted cytokine therapies also require further investigation. Given that their abundance in peripheral blood correlates with tissue resolution and treatment outcomes, the DNTs may be useful biomarker to track therapeutic efficacy.

## Methods

### Patient cohorts and clinical sample processing

We established an IBD biobank at the Liangzhu Laboratory, Zhejiang University, in collaboration with the Department of Gastroenterology at the Second Affiliated Hospital of Zhejiang University School of Medicine and the Department of Gastroenterology at the First Affiliated Hospital of Zhejiang University School of Medicine. A total of 108 CD patients were enrolled across multiple experimental cohorts (one patient contributed to both the spatial transcriptomics and mIHC cohorts). Peripheral blood samples were collected from 27 patients with CD (UNT, n = 9; NR, n = 13; R, n = 5) for flow cytometric immunophenotyping. An additional cohort of 8 CD patients (UNT, n = 4; NR, n = 2; R, n = 2) contributed peripheral blood samples for the isolation of primary TCRαβ⁺ DNT cells used in DNT-human monocyte-derived macrophage (HMDM) co-culture experiments. Intestinal mucosal biopsies were obtained from 32 patients (UNT, n = 11; NR, n = 11; R, n = 10) for spatial transcriptomics and single-cell RNA sequencing analyses, including 13 patients for Stereo-seq (UNT, n = 4; NR, n = 5; R, n = 4) and 19 patients for scRNA-seq (UNT, n = 7; NR, n = 6; R, n = 6). PBMC samples for scRNA-seq were collected from an independent cohort of 25 CD patients (UNT, n = 8; NR, n = 11; R, n = 6). In addition, mIHC staining was performed on biopsies from 17 patients (UNT, n = 5; NR, n = 7; R, n = 5). All participants provided written informed consent, and the research protocol was approved by the Institutional Review Boards (IRBs) of the Second Affiliated Hospital (Protocol Nos. 2021-0633, 2022-0047, 2023-1041 and 2025-0384) and the First Affiliated Hospital (Protocol No. 2025-285).

Comprehensive clinical metadata were prospectively collected at the time of sampling and are summarized in Supplementary Table 1. Treatment response was assessed at the time of the follow-up colonoscopy or clinical review, which were performed at the discretion of the physician. Endoscopic response served as the primary criterion: patients with a post-treatment Simple Endoscopic Score for Crohn’s Disease (SES-CD) < 3 were classified as responders (R), consistent with established definitions of mucosal healing^37^. In the absence of follow-up colonoscopy, composite biomarker criteria were applied (fecal calprotectin < 250 µg/g and C-reactive protein (CRP) < 10 mg/L)^38^. Patients not meeting these criteria were classified as non-responders (NR). CD diagnosis was confirmed using standardized endoscopic, radiologic, and histologic criteria^39,40^.

Mucosal biopsies were obtained from inflamed regions of the colon, rectum or terminal ileum and processed according to downstream applications: formalin-fixed and paraffin-embedded for mIHC; embedded in O.C.T. Compound (Sakura Finetek, Torrance, CA, USA; cat. no. 4583) and snap-frozen for spatial transcriptomics (Stereo-seq); or preserved in MACS® Tissue Storage Solution (Miltenyi Biotec, Bergisch Gladbach, Germany; cat. no. 130-100-008) for enzymatic dissociation and 10x Genomics library preparation.

### Tissue dissociation and cell preparation for scRNA-seq

Tissues were minced on ice and digested with 0.25% Trypsin and 10 μg/mL DNase I in PBS (supplemented with 5% FBS) at 37°C for 40 minutes with shaking (50 rpm). To maximize cell viability, the supernatant containing dissociated cells was collected every 20 minutes and replaced with fresh digestion buffer. The resulting suspension was filtered through a 40 μm nylon strainer, followed by red blood cell lysis. After washing with DPBS containing 0.4% FBS, cell viability was assessed by 0.4% Acridine Orange/Propidium Iodide (AO/PI) staining on a Countstar Rigel S2 (Countstar, Shanghai, China). Samples with high viability were processed for library construction.

### 10x Genomics library preparation and sequencing

Single-cell RNA-seq (scRNA-seq) libraries were generated using the Chromium Single Cell 3′ Reagent Kit v3.1 (10x Genomics, Pleasanton, CA, USA) following the manufacturer’s instructions. Briefly, single cells were encapsulated into Gel Beads-in-emulsion (GEMs) using the Chromium Controller (10x Genomics), followed by cell lysis, barcoding, and reverse transcription. After GEM breakage, the barcoded cDNA was amplified via PCR. Library quality and size distribution were validated using an Agilent 2100 Bioanalyzer (Agilent Technologies, Santa Clara, CA, USA), and concentrations were quantified using a Qubit 4.0 Fluorometer (Thermo Fisher Scientific, Waltham, MA, USA). Sequencing was performed on an Illumina NovaSeq X Plus platform (Illumina, San Diego, CA, USA) with a 2×150 bp paired-end sequencing strategy.

### scRNA-seq data processing

The raw FASTQ files generated with the 10x Genomics Chromium platform were aligned to the human GRCh38 (hg38) reference genome and quantified using the Cell Ranger (v7.2.0). All scRNA-seq data were processed using SoupX (v1.5.2) to correct for ambient RNA contamination. The contamination fraction (ρ) was estimated using the autoEstCont function, with default settings for RNA data. The SoupX-corrected counts were used as input for all downstream analyses. Quality control was performed on cells on the basis of three metrics: total unique molecular identifier (UMI) count, number of detected genes and proportion of mitochondrial gene count per cell. Specifically, cells with fewer than 100 detected genes or with >20% mitochondrial transcripts were excluded. Genes expressed in fewer than 5 cells were also removed. After quality control, we normalized raw counts by their size factors using Scanpy and subsequently performed log1p transformation. The normalized, log-transformed expression matrix was used for all downstream analyses.

### Dimensionality reduction, batch effect correction, clustering, and annotation

Analysis of normalized data was performed using the Scanpy Python package. Following initial quality control (QC), highly variable genes (HVGs) were selected based on variance across all cells. The dataset was then normalized by scaling the data to a maximum value of 10 and performing principal component analysis (PCA). The explained variance ratio of the principal components was visualized to assess the appropriate number of components to use for downstream analysis. To mitigate inter-sample effects, pyharmony (v1.0.21; integration key = sample) was applied on the PCA embedding. A k-nearest neighbor (kNN) graph was then built on the Harmony-corrected space using 20 PCs and k = 40 neighbors, and UMAP was computed for visualization. Leiden community detection (resolution = 0.1) defined transcriptional clusters. Cluster identities were assigned by manual curation of canonical markers supported by Scanpy rank-based differential expression (Wilcoxon; Benjamini–Hochberg correction) and cross-referenced against established atlases.

### Identification of *IL10*⁺*EOMES*⁺ DNTs in CD PBMC scRNA-seq

Raw sequencing reads from PBMC samples were aligned to the GRCh38 reference genome using Cell Ranger (v9.0.1, 10x Genomics). Quality control was performed using Scanpy (v1.10.4), retaining cells with >400 and <5,000 detected genes, <15% mitochondrial reads, and <25,000 total counts. Doublets were removed using Scrublet. T cells were extracted based on lineage annotations (lineage = “T”). Raw counts were extracted from the “counts” layer. Highly variable genes (n = 3,000) were selected using the Seurat v3 method with per-sample batch correction. scVI (n_latent = 30, n_layers = 2, gene_likelihood = “zinb”, batch_key = “sample”) was trained for up to 200 epochs with early stopping. Leiden clustering was performed on the scVI latent space at resolution 1.5. Contaminating populations (NK cells, monocytes, erythroid cells, and low-quality clusters) were removed, followed by re-clustering at the same resolution. Cluster 15 was annotated as *IL10*⁺*EOMES*⁺ DNT based on differential expression analysis (Wilcoxon rank-sum test) and canonical marker assessment, characterized by co-expression of *IL10*⁺*EOMES*⁺ DNT marker genes (*EOMES, IL10, GZMK, HLA-DRA, CD74)* and absence of *CD4* and *CD8A*. A total of 326 *IL10*⁺*EOMES*⁺ DNT cells were identified across PBMC samples.

### Cross-compartment analysis of CD PBMC and intestinal tissue scRNA-seq

T cells in peripheral blood and intestinal tissue T cells were merged on 21,264 common genes using raw count matrices. scVI integration was performed with sample as batch key and compartment (PBMC vs. tissue) as a categorical covariate (n_latent = 30, n_layers = 2, gene_likelihood = “zinb”, max_epochs = 200 with early stopping). Joint UMAP embedding was computed from the scVI latent space. For gene expression analyses, counts were normalized to 10,000 per cell and log1p-transformed. Mean log-normalized expression was computed per gene for PBMC *IL10*⁺*EOMES*⁺ DNTs in peripheral blood and tissue. Transcriptome-wide similarity of peripheral blood and intestinal tissue was assessed by Pearson correlation of the mean expression vectors.

Migration-related gene expression profiling. Expression of curated migration-related gene panels — covering tissue residency, lipid receptor signaling, transcription factors, adhesion, integrins, chemokine receptors, and S1P receptors — were extracted for major T cell subsets (*IL10*⁺*EOMES*⁺ DNTs, Tregs, CD4⁺ T, CD8⁺ T, and γδT) in both PBMC and tissue compartments. Mean expression per gene per cell type–compartment combination was Z-score normalized across cell types for heatmap visualization.

Tissue migration module scoring. Module scores were computed using sc.tl.score_genes for four migration-related programs: Adhesion (*SELPLG, ITGAL, ITGB2, ITGA4, ITGB1, ITGB7, CD44*), Diapedesis (*CD99, PECAM1, JAM2, JAM3, RAC2, CORO1A, MMP9*), Egress (*S1PR1, KLF2, SELL, CCR7, TCF7, LEF1, BACH2*), and Retention (*CD69, ITGAE, ITGA1, CXCR6, ZNF683, RGS1, RUNX3, PRDM1*). Mean scores were compared across T cell subsets in PBMC and tissue compartments using radar plots.

Pseudotime trajectory analysis. Diffusion pseudotime analysis was performed on the 356 *IL10*⁺*EOMES*⁺ DNT cells (PBMC, n = 326; tissue, n = 30). A nearest-neighbor graph (k = 15) was constructed on the scVI latent space, followed by diffusion map embedding (n_comps = 10). The root cell was defined as the PBMC *IL10*⁺*EOMES*⁺ DNT cell closest to the centroid of all PBMC *IL10*⁺*EOMES*⁺ DNTs in diffusion map space. Diffusion pseudotime (DPT) was computed using sc.tl.dpt. Pseudotime values were compared between PBMC and tissue *IL10*⁺*EOMES*⁺ DNTs using the two-sided Wilcoxon rank-sum test.

### Stereo-seq library preparation, sequencing and data processing

All CD biopsy tissues were pre-frozen in optimal cutting temperature compound and processed following the Stereo-seq protocol^16^. Briefly, tissues were sectioned at 10 µm using a CM1950 cryostat (Leica, Wetzlar, Germany). Sections were adhered to the Stereo-seq chip and incubated at 37 °C for 3 minutes, followed by fixation in methanol at –20 °C for 40 minutes. Adjacent sections were mounted onto glass slides for H&E staining. Tissue patches on the chips were permeabilized at 37 °C for 10 minutes using 0.1% pepsin (Sigma-Aldrich, St. Louis, MO, USA; cat. no. HY-P1635) in 0.01 M HCl buffer (pH 2.0), and washed with 0.1× SSC buffer (Thermo Fisher Scientific, Waltham, MA, USA; cat. no. AM9770) supplemented with 0.05 U/μL RNase inhibitor (Thermo Fisher Scientific, cat. no. AM2696). Then the released RNAs were captured by the DNB probes and reverse-transcribed overnight at 42 °C (10 U/μL SuperScript II, 1 mM dNTPs, 1 M betaine, 7.5 mM MgCl_2_, 5 mM DTT, 2 U/μL RNase inhibitor, 2.5 μM Stereo-TSO, and 1× First-Strand buffer). After reverse transcription, tissue patches were washed twice in 0.1× SSC buffer, and digested using tissue removal solution (STOmics, BGI-Shenzhen, Shenzhen, China; cat. no. 1000028505) at 37 °C for 30 minutes. The cDNAs on the chips were then released by incubating with 400 μL cDNA release solution (STOmics, cat. no. 1000028512) for 3 hours at 55°C, and washed once with 400 μL of 0.1× SSC buffer. All cDNAs were purified with 0.8× VAHTS DNA Clean Beads (Vazyme Biotech, Nanjing, China; cat. no. N411-01), and amplified using KAPA HiFi Hotstart Ready Mix (Roche, Basel, Switzerland; cat. no. KK2602) with 0.8 μM cDNA-PCR primers. PCR reactions were conducted as follows: first incubation at 95 °C for 5 minutes, 15 cycles of 98 °C for 20 seconds, 58 °C for 20 seconds, 72 °C for 3 minutes, and a final incubation at 72 °C for 5 minutes. PCR products were purified using 0.6× VAHTS DNA Clean Beads (Vazyme, cat. no. N411-01) and quantified using a Qubit™ dsDNA Assay Kit (Thermo Fisher Scientific, cat. no. Q32854).

For each sample, 20 ng of cDNA was fragmented using in-house Tn5 transposase at 55 °C for 10 minutes, then terminated by adding 0.02% SDS and mixing gently at 37 °C for 5 minutes. 25 μL of fragmentation product was mixed with 1× KAPA HiFi Hotstart Ready Mix, 0.3 μM Stereo-Library-F primer, and 0.3 μM Stereo-Library-R primer in a total volume of 100 μL with the addition of nuclease-free H_2_O. The mixture was amplified by PCR as follows: first incubation at 95 °C for 5 minutes, 13 cycles at 98 °C for 20 seconds; 58 °C for 20 seconds, 72 °C for 30 seconds, and a final incubation at 72 °C for 5 minutes. The PCR products were purified with VAHTS DNA Clean Beads (0.6× and 0.2×; Vazyme, cat. no. N411-01) and were finally sequenced on an MGI DNBSEQ-Tx sequencer. The raw FASTQ files were then processed by SAW (v6.1) using the human GRCh38 (hg38) reference genome.

### Data projection and label transfer using scArches

To validate and interpret the newly identified cell subpopulations, we performed label transfer of public single-cell datasets onto our in-house reference using scArches (v0.5.5). The reference model was trained using scVI (two layers, 50-dimensional latent space, default hidden size = 128), with covariate encoding enabled and layer normalization applied to both encoder and decoder. Public datasets were preprocessed to match the same gene set and normalized following the scVI framework. These query datasets were then projected into the latent space of the reference model using scArches while preserving the learned structure and annotations of the reference.

After projection, cell-type labels were transferred from the reference to the query datasets using a k-nearest neighbor (kNN) majority-voting approach in the shared latent space. For each projected cell, the label corresponding to the majority of its nearest reference neighbors was assigned. The consistency of transferred labels was evaluated by comparing marker gene expression patterns between the projected query cells and the corresponding annotated reference clusters. This approach enabled robust validation of our newly defined subpopulations and confirmed their transcriptional correspondence across independent datasets.

### Differential expression and functional enrichment analysis

Differentially expressed genes (DEGs) among distinct T cell subpopulations were identified using the rank_genes_groups function implemented in the Scanpy Python package. The two-sided Wilcoxon rank-sum test was applied, and genes with an adjusted *P* < 0.05 (Benjamini–Hochberg correction) were considered significantly differentially expressed. To explore the biological relevance of DEGs, functional enrichment analyses were performed using the clusterProfiler R package (v4.10.0). Gene identifiers were mapped using the org.Hs.eg.db annotation database. Enrichment analysis was conducted with the enricher function under default parameters, based on the hypergeometric distribution. Multiple testing correction was performed using the Benjamini–Hochberg method, and terms with an adjusted *P* < 0.05 were regarded as significantly enriched. The enrichment results were visualized as bar plots and dot plots using clusterProfiler and ggplot2.

### Cell–cell communication analysis (CellChat)

Cell–cell communication among major lineages was inferred with CellChat (v2.1.2) using the CellChatDB ligand–receptor knowledge base^41^. Following object annotation and detection of overexpressed ligands/receptors (package defaults), we estimated interaction probabilities with computeCommunProb (type = “triMean”), which accounts for population size and summarizes mean gene expression using the trimean, as described in the original manuscript. We then aggregated pathway-level communication using computeCommunProbPathway and visualized networks with netVisual_aggregate, netVisual_chord_gene, and netVisual_bubble. To ensure adequate sampling within each sender–receiver pair, interactions were filtered with filterCommunication (min.cells = 10); all other parameters were kept at defaults. Analyses were performed at the major lineage level, with a focused interrogation of the IL-10 signaling pathway to examine outgoing and incoming communication involving *IL10*⁺*EOMES*^+^ DNT cells and other lineages. Pathway-specific gene sets and family (“Pathways”) annotations were followed the CellChat reference.

### Spatial domain identification and anatomic region annotation

We adopted the methods of He et al. and Shi et al.^42,43^, replacing the high-dimensional gene expression matrix with a scVI-derived latent feature matrix to mitigate batch effects^44^. After the preprocessing described above, we constructed spatially smoothed feature vectors for each spot by concatenating the vectors of its 30 nearest spatial neighbors (including itself). Smoothed features from all samples were merged for principal component analysis (PCA), and a k-nearest-neighbor graph on the top PCs was clustered with the Leiden algorithm to delineate spatial domains. Domains were then annotated to intestinal anatomical regions by jointly reviewing H&E morphology (co-registered to the array) and cluster-level marker genes, ensuring concordance between histology and transcriptomic partitions; where necessary, boundaries were refined based on consensus of H&E and markers.

### Spatial mapping with cell2location

To map all single-cell populations onto spatial transcriptomic data, we integrated our scRNA-seq reference with BGI Stereo-seq Bin50 count matrices using cell2location (v0.9.0)^45^. Briefly, we leveraged the negative binomial regression model implemented in cell2location (RegressionModel) to estimate reference cell-type signatures from the SoupX-corrected scRNA-seq dataset. The reference model was trained with the following settings: max_epochs = 250 and train_size = 1 (full-batch training). Subsequently, we employed the learned reference to decompose Bin50 mRNA counts and estimate per-bin abundances of all scRNA-defined populations. In this step, cell2location was run with max_epochs = 30,000 (full-batch; batch_size = None, train_size = 1), N_cells_per_location = 10, and detection_alpha = 200 (other parameters at defaults). Posterior summaries were derived from 1,000 posterior samples, and the resulting abundance maps were used to visualize spatial organization and quantify regional enrichment across sections.

### Spatial signaling inference with COMMOT

We adopted COMMOT to infer ligand–receptor–mediated signaling activity and spatial signal directions on Stereo-seq Bin50 data^46^. In brief, COMMOT formulates ligand and receptor expression as two spatially coupled distributions (cost = Euclidean distance), yielding an optimal transport–based estimate of pathway activity. For each sample, we queried the CellChatDB (human) ligand–receptor catalog and restricted the analysis to the CXCL signaling family, retaining pairs expressed in at least 0.1% of cells/spots (min_cell_pct = 0.001). Spatial communication was computed with dis_thr = 500 µm to constrain sender–receiver centroid distances, with heteromeric complexes enabled and pathway-level aggregation (pathway_sum = True). We then derived direction fields using k = 5 nearest neighbors to interpolate the cell-by-cell communication matrix into a vector field over the tissue plane. For visualization, we summarized receiver fields on a regular grid and overlaid them on cluster annotations (background = region); all other parameters followed COMMOT defaults. Results were generated on a per-sample basis.

### In situ spatial communication analysis with CytoSignal

We employed CytoSignal to detect *in situ* ligand–receptor–mediated communication on Stereo-seq Bin50 sections^47^. For each sample, log-normalized RNA expression and spot centroids (x, y) were supplied from the Seurat object, with major groups defined by the tissue label. The built-in interaction database in CytoSignal, which is based on CellPhoneDB v2, was loaded; feature identifiers were harmonized to the database schema, and low-information spots were filtered (counts ≥ 300). Local spatial scale parameters were estimated (scale factor = 0.5), a spatial nearest-neighbor graph was constructed, and missing ligand–receptor evidence was imputed. We then computed interaction scores and called significant LR interactions using p ≤ 0.5, reads ≥ 50, and signal score ≥ 50; remaining settings followed package defaults. Results were saved per sample for downstream comparison and visualization.

### Integration of spatial transcriptomics and GWAS data using gsMap

To identify genetically relevant, spatially localized cell states within the intestinal mucosa in IBD, we applied gsMap^48^, a computational framework that integrates spatial transcriptomic profiles with GWAS summary statistics. In the gsMap framework, each cell (spot-resolved cell state) was embedded into a low-dimensional representation that captures both molecular and spatial context. Gene specificity scores were then computed for each cell based on the learned latent space, representing how specifically each gene is expressed within that cell’s spatial context. These gene specificity scores were subsequently integrated with GWAS signals for Crohn’s disease (GWAS Catalog: GCST90446792). Using precomputed LD scores and SNP weights from the 1000 Genomes Project European reference panel (Phase 3), gsMap estimated the heritability enrichment for each spatial cell by modeling the association between GWAS summary statistics and spatially defined LD scores. Specifically, gsMap score quantified the spatial correlation between tissue regions and disease susceptibility. The resulting *P* values were converted into association scores via a −log10 transformation, where higher values indicated a stronger statistical association with the disease state.

### Trajectory analysis using Palantir

Differentiation trajectories within the ALN region were reconstructed using Palantir^49^. Spatial transcriptomic data (Bin50) were normalized, and feature selection was conducted using differentially expressed genes across conditions (UNT, R, NR) to prioritize biological heterogeneity. Following dimensionality reduction via PCA and Diffusion Maps, the trajectory root was objectively identified within the “UNT” population using Diffusion Pseudotime (DPT). Terminal states were defined as the distinct “R” and “NR” outcomes. Palantir modeled the differentiation continuity and branch probabilities, with lineage-specific gene trends characterized using Generalized Additive Models (GAMs).

### Visualization of spatial distributions via kernel density estimation (KDE)

KDE plots were generated using the seaborn function kdeplot. Kernel density estimation was performed on a 50-bin grid with parameters including bw_adjust = 0.25, thresh = 0.6, and alpha = 0.6 (parameters may be adjusted according to specific circumstances).

### mIHC staining

Formalin-fixed paraffin-embedded (FFPE) tissues from patients were cut into 3 μm sections and stained with mIHC using Opal 6-Plex Manual Detection Kit (Akoya Biosciences, Marlborough, MA, USA; cat. no. NEL861001KT). Tissue slides were baked at 60°C in an oven for 1 hour, dewaxed in xylene, and rehydrated in a series of ethanol. After rehydration, slides were fixed in 10% neutral buffered formalin for 20 minutes. For antigen retrieval, microwave treatment (MWT) was performed with Tris-EDTA buffer (pH 9.0 and pH 6.0, depending on specific antigen) for up to 15 minutes and 3% hydrogen peroxide was used to block endogenous peroxidase at room temperature (RT) for 10 minutes. Nonspecific binding was blocked with 1× antibody diluent/block (NEL861001KT) at room temperature for 10 minutes. Slides were then incubated with primary antibodies (diluted in 1× antibody diluent/block) at 37°C for 1 hour, followed by incubation with 1× Opal Polymer HRP Ms + Rb (NEL861001KT) at room temperature for 10 minutes. Then, tyramide signal amplification (TSA) was performed with different Opal dye (Opal 480, 520, 570, 620, 690 and 780, NEL861001KT) diluted with Opal working solution at 1:100. Thereafter, the antibody-TSA complex was removed by MWT. Multiplex staining was performed by repeating these steps in order. Finally, sample slides were stained with all 6 different markers with nuclei labelled by DAPI (NEL861001KT, 1:10 dilution). Primary antibodies and Opal fluorophores used in three staining panels are listed in Supplementary Table 9. Whole-slide images (WSIs) were captured with the PhenoImager™ Fusion (Akoya Biosciences) and spectral unmixing was performed in InForm (Akoya Biosciences).

### mIHC image analysis

Spectrally unmixed TIFF files generated by InForm software were imported into QuPath (v0.6.0) for whole-slide image assembly and background subtraction in ImageJ (v1.54) ^50^. Assembled images were subsequently processed using a custom computational pipeline (Extended Data Fig. 7a, COMET, available at https://github.com/jiaqi-bio/COMET).

Image preprocessing. Whole-slide images were tiled into 1024×1024-pixel fields of view (FOVs) with a 102-pixel overlap between adjacent tiles (∼10% of tile width) to ensure complete capture of cells at tile boundaries. Tiles with insufficient tissue signal (standard deviation of pixel intensity < 10) were discarded. Individual marker channels were extracted from each tile and saved as single-channel TIFF files for downstream processing.

Cell segmentation. To maximize segmentation accuracy for T cell subsets with both nuclear and membrane markers, a two-channel input image was constructed for each FOV. Nuclear signal was generated by per-channel percentile normalization (1st–99th percentile of non-zero pixels) followed by summation of DAPI and EOMES channels. Membrane signal was generated by the same procedure applied to CD3ε, CD4, CD8α, and TCRβ channels. Each normalized channel was clipped to [0, 1] before summation to prevent signal dominance by any single marker. Cell segmentation was performed using Cellpose-SAM with the pretrained cpsam model^51^, a flow threshold of 0.8, and a cell probability threshold of 0.0.

To resolve cells captured in overlapping tile regions, a de-duplication procedure was applied. First, cells touching tile borders were removed using a 2-pixel buffer to exclude incomplete boundary cells. Second, all per-FOV segmentation masks were projected onto a virtual global canvas according to their tile coordinates. Cells for which more than 10% of pixels overlapped with a cell already assigned in a prior tile were classified as duplicates and discarded. Deduplicated masks were re-exported per FOV for downstream analysis.

Marker classification. Per-cell marker positivity probabilities were predicted using Nimbus^52^, a pre-trained deep learning model that classifies marker expression directly from multiplexed image data on a per-channel basis. The following markers were classified: CD3ε, CD4, CD8α, TCRβ, CD45, and EOMES. For each marker, a positivity threshold was determined by applying Otsu’s method53 to the distribution of Nimbus probability scores across all cells, followed by multiplication by a marker-specific correction factor: CD3ε×1.0, TCRβ×1.2, EOMES×1.5, CD4×0.8, CD8α×0.3, CD45×1.0. These factors were empirically derived to account for differences in marker expression dynamics and antibody signal characteristics. To resolve CD4/CD8α co-positivity arising from classification uncertainty, double-positive cells were corrected by reverting the marker with the lower Nimbus probability score to negative.

Cell type assignment. Cells were assigned to phenotypes using the following combinatorial marker logic: αβ T cells were defined as CD3ε^+^TCRβ^+^; among these, CD4^+^ T cells as CD3ε^+^TCRβ^+^CD4^+^, CD8α^+^ T cells as CD3ε^+^TCRβ^+^CD8α^+^, and DNT cells as CD3ε^+^TCRβ^+^CD4^−^CD8α^−^. DNT cells were further stratified by EOMES expression into EOMES^+^ DNT and EOMES^−^ DNT subsets. γδ T cells were defined as CD3^+^TCRβ^−^. CD45^+^CD3^−^ cells were classified separately as non-T leukocytes. Classified cells were exported to QuPath for visualization and reviewed by experienced histology technicians.

Validation. Pipeline performance was assessed against manual annotations at two levels. Segmentation accuracy (Layer 1) was evaluated using precision, recall, and F1 score by matching predicted cell centroids to manually annotated centroids across 9 FOVs from 6 patient samples, totaling 5,806 cells. F1 scores were compared between two conditions: with and without input normalization. Classification accuracy (Layer 2) was evaluated by comparing pipeline-assigned cell types against expert annotations of DNT cells. Two baseline conditions were included: Baseline A, in which channel normalization was omitted prior to signal fusion; and Baseline B, in which the positivity threshold for each cell marker was simply defined as the midpoint of the raw 0-1 Nimbus prediction values, i.e., 0.5. These two baseline conditions were compared against the complete optimized pipeline, which applies sample-level Otsu auto-thresholds multiplied by tuned correction factors (CD3ε = 1.0, CD4 = 0.8, CD8α = 0.3, EOMES = 1.5, TCRβ = 1.2) on intensity-normalized images. Input normalization showed no significant effect on segmentation precision but significantly improved recall (0.690 to 0.807, P = 0.027, Wilcoxon signed-rank test) and F1 score (0.832 to 0.874, P = 0.027; Extended Data Fig. 7b,c). For single-marker classification, k-optimized thresholds substantially improved CD8α detection, increasing recall from 0.54 to 0.89 and F1 from 0.67 to 0.76, approaching the theoretical maximum (F1 = 0.78; Extended Data Fig. 7d). For the remaining markers (CD3ε, CD4, EOMES, TCRβ), both Nimbus default and k-optimized thresholds performed close to their respective theoretical maximum F1 scores, indicating robust classification regardless of threshold strategy. For end-to-end validation of the target EOMES^+^TCRβ^+^ DNT population, the normalized k-optimized pipeline achieved a precision of 0.55, recall of 0.66, and F1 score of 0.60, representing a 15% relative improvement in F1 over the Nimbus default threshold (precision = 0.40, recall = 0.74, F1 = 0.52; Extended Data Fig. 7e). The optimized pipeline intentionally prioritized precision over recall, as false-positive DNT assignments are more detrimental to downstream spatial distance calculations than false negatives. Given that DNT classification requires combinatorial gating across five markers, cumulative threshold errors are expected, and the achieved performance reflects robust detection of this rare multi-marker cell population.

### T cell-enriched tissue definition

To systematically define T cell-enriched tissue regions across whole-slide images, we implemented an automated spatial masking algorithm based on the coordinate distribution of CD3ε^+^ T cells. First, individual cells were classified as CD3ε-positive using the COMET method described above. The global spatial coordinates of all identified CD3ε^+^ T cells were then mapped onto a scaled two-dimensional binary array (scale factor = 0.25) to represent discrete cell locations. To convert discrete cell coordinates into a continuous spatial density map, a Gaussian smoothing filter (σ *=* 5) was applied. Mathematical morphology operations, including binary closing and opening (or small object removal), were applied to the segmented map to fill internal holes and eliminate isolated, sparse cell clusters. The resulting contiguous polygons were defined as ALN and FTI according to experienced morphology.

### Cell-cell distance calculation

Cell–cell distances were calculated using a cKDTree nearest-neighbor approach (SciPy, v1.17.0)^54^. For each specific T cell (query), the Euclidean distance to the nearest MerTK^+^CD68^+^ macrophage (anchor) was calculated. Crucially, this spatial search was strictly confined within identical spatial compartments (e.g., a T cell in a specific nest was only paired with a macrophage within the same nest) to reflect localized microenvironmental interactions. To avoid pseudo-replication at the single-cell level, the distances of all T cells within a given region of interest (ROI) were aggregated, and the median distance was utilized as the representative spatial metric for that ROI.

### Spatial point-pattern analysis

Spatial coordinates and study window. All spatial analyses were performed on cell centroid coordinates (Global_X, Global_Y) obtained from the segmentation output at the global sample level. The analysis included 5 R samples and 4 NR samples. For each sample, the global study window was defined as the convex hull of all detected cell centroids. The corresponding hull area was used as the observation-window area for estimation of spatial summary statistics^27,28,55^.

Cross-type spatial statistics. To quantify the spatial relationship between MerTK+ macrophages and each T-cell subset, we computed the cross-type pair-correlation function gᵢⱼ(r) and the transformed cross-type Ripley statistic Lᵢⱼ(r), where i denotes the anchor population and j denotes the query population^27,28,55^. MerTK^+^ macrophages were treated as anchor cells and T-cell subsets as query cells. For gᵢⱼ(r), the number of query cells within concentric annuli around each anchor cell was counted at radius r and normalized by the expected count under spatial independence using the sample-specific query-cell intensity. Values of gᵢⱼ(r) > 1 indicate excess local query-cell density around anchors relative to independence. For Lᵢⱼ(r), we first estimated the cross-type K_ij(r) statistic from the cumulative number of query cells within distance r of each anchor cell and then applied the standard variance-stabilizing transformation Lᵢⱼ(r) = sqrt(K_ij(r)/pi) − r. Values of Lᵢⱼ(r) > 0 indicate positive spatial association relative to independence. Both statistics were implemented using an anchor-centered convention so that MerTK^+^ macrophages served as the reference population throughout. Curves were evaluated at 20-pixel intervals. With a pixel size of 0.25 μm, this corresponded to 5-μm steps. gᵢⱼ(r) was calculated over radii of 20–400 pixels (5–100 μm), and Lᵢⱼ(r) over 20–340 pixels (5–85 μm). Group-level curves were plotted as the mean ± s.e.m. across samples.

Window-based AUC summaries. To summarize spatial association over biologically interpretable distance ranges, we calculated baseline-centered areas under the curve (AUCs) within prespecified radius windows. For gᵢⱼ(r), the baseline was 1; for Lᵢⱼ(r), the baseline was 0. The principal windows used for inference were 20–100 pixels (5–25 μm) for gᵢⱼ(r) and 100–200 pixels (25–50 μm) for Lᵢⱼ(r), corresponding to short-range and intermediate-range spatial association, respectively. For pairwise comparisons, the observed contrast in each sample was defined as ΔAUC = AUC_target − AUC_comparator, where the target population was EOMES^+^TCRβ^+^ DNT cells and the comparator was the indicated alternative T-cell subset.

Random-labeling permutation test. To test whether the spatial association of EOMES^+^TCRβ^+^ DNT cells with MerTK^+^ macrophages exceeded that of comparator T-cell subsets, we performed sample-stratified random-labeling permutation tests ^28,55^. Within each sample, coordinates from the target and comparator subsets were pooled, and labels were randomly reassigned while preserving the original number of cells in each subset. MerTK^+^ macrophage anchor coordinates and the sample-specific study window were held fixed. This procedure tests the null hypothesis that, conditional on the observed pooled cell geometry, target and comparator labels are exchangeable with respect to their spatial relationship to MerTK^+^ macrophages. For each comparison, the test statistic was the mean ΔAUC across evaluable samples within a group. Two-sided Monte Carlo *P* values were computed from 199 permutations as (1 + number of permuted statistics with |T_perm| >= |T_obs|) / (199 + 1). Because 199 permutations were used, the minimum attainable empirical *P* value was 0.005.

### Flow cytometry of human PBMCs

Peripheral blood was collected in heparinized tubes and processed within 4 hours to preserve leukocyte viability. Peripheral blood mononuclear cells (PBMCs) were isolated via Ficoll-Paque density gradient centrifugation (Cytiva, Marlborough, MA, USA; cat. no. 17544202). For cytokine detection, freshly isolated PBMCs were cultured in RPMI 1640 medium (Thermo Fisher Scientific, cat. no. 61870127) supplemented with 10% FBS and stimulated with BD Pharmingen™ Leukocyte Activation Cocktail (BD Biosciences, San Jose, CA, USA; cat. no. 550583) for 4 hours at 37°C in a 5% CO2 incubator. Following stimulation, cells were harvested and incubated with Human TruStain FcX (BioLegend, San Diego, CA, USA; cat. no. 422302, RRID: AB_2818986) to block Fc receptors. Cells were then labeled with a surface antibody panel including CD45 (BD Biosciences, cat. no. 563204, RRID: AB_2738067), CD3 (BD Biosciences, cat. no. 563219, RRID: AB_2738076), CD8 (BioLegend, cat. no. 344748, RRID: AB_2629584), CXCR4 (BioLegend, cat. no. 306514, RRID: AB_2089651), and CD4 (BioLegend, cat. no. 300530, RRID: AB_893322).

For the detection of intracellular markers, cells were fixed and permeabilized using the Transcription Factor Staining Buffer Set (BD Biosciences, cat. no. 562574, RRID: AB_2869424). Intracellular staining was performed for FOXP3 (BD Biosciences, cat. no. 560045, RRID: AB_1645411) and IL-10 (BioLegend, cat. no. 506804, RRID: AB_315454). Data were acquired on a BD LSRFortessa flow cytometer (BD Biosciences, San Jose, CA, USA), with the APC channel utilized to detect the Alexa Fluor 647 signal. To ensure high-quality data acquisition, a hierarchical gating strategy was implemented: (i) morphological identification of the leukocyte population and exclusion of debris (FSC-A vs. SSC-A); (ii) doublet removal (FSC-A vs. FSC-H); and (iii) selection of CD45⁺ cells for downstream T cell subtyping. DNT cells were defined as the CD3^+^CD4^-^CD8^-^ population. All data were analyzed using FlowJo software (v10).

### Construction and scRNA-seq analysis of T cell transfer colitis model

Male C57BL/6 (WT), *Il10*^−/−^, and *Rag1*^−/−^ mice (8–10 weeks old) were used in this study. All mice were maintained under specific pathogen-free (SPF) conditions. All animal experiments were performed in accordance with the institutional guidelines and approved by the Animal Care and Use Committee of Zhejiang University (No. ZJU20230374). Donor naïve CD4^+^ T cells were isolated from the spleens of WT and *Il10*^−/−^ mice. Single-cell suspensions were prepared by mechanical dissociation of the spleen through a 70 μm cell strainer. Naïve CD4^+^CD62L^high^ CD44^low^ T cells were purified using the EasySep™ Mouse Naïve CD4^+^ T Cell Isolation Kit (STEMCELL Technologies, Vancouver, BC, Canada; cat. no. 19765) per manufacturer’s instructions. To induce colitis, 5×10^5^ purified naïve CD4^+^ T cells were resuspended in 200 μL PBS and injected into *Rag1^−/−^* recipient mice (6 for WT, 6 for *Il10^−/−^*) via the tail vein (i.v.). Four weeks post-transfer, mice were euthanized. Distal colon tissues were harvested and fixed in 4% PFA for H&E staining. For scRNA-seq, fresh colon tissues were enzymatically digested into single-cell suspensions. scRNA-seq was performed on intestinal cells from *Il10*^−/−^ and WT T cell transfer recipients, using the 10x Genomics Chromium platform. The raw FASTQ files were processed by Cell Ranger (v9.0.1) with GRCm39 reference downloaded from 10x Genomics. The filtered feature matrix files were used as input for Scanpy. After merging all files, the cells with gene counts more than 7000 or fewer than 500 and mitochondrial percentage more than 20% were removed. The genes were also filtered if the genes were expressed in fewer than 3 cells. We removed the doublet cells and batch effect by scrublet and scVI, respectively. Then the cell clusters were detected using the scVI embedding and the cluster marker genes were calculated by the two-sided Wilcoxon rank-sum test in Scanpy. Finally, the cell types were identified by the marker genes and shown on a dot plot. To determine DEGs, each subcluster was selected to compare between *Il10*^−/−^ and WT by the two-sided Wilcoxon rank-sum test. Genes were considered to be DEGs if the *P* value was < 0.05 and |fold change| > 1.5.

### Isolation and co-culture of DNT and HMDM

Human monocytes were isolated from PBMCs using the EasySep™ Human Monocyte Enrichment Kit (STEMCELL Technologies, cat. no. 19059) through immunomagnetic negative selection. Purified monocytes were seeded into 96-well plates (50,000 cells/well) and cultured in ImmunoCult™-SF Macrophage Medium (STEMCELL Technologies, cat. no. 10961) supplemented with 50 ng/mL recombinant human M-CSF (Thermo Fisher Scientific, cat. no. 300-25-50UG). On Day 3, half of the medium was replenished with fresh medium containing 100 ng/mL human M-CSF to maintain macrophage differentiation. Total T cells were isolated from PBMCs of the same patient using the EasySep™ Human T Cell Isolation Kit (STEMCELL Technologies, cat. no. 17951). To further purify the DNT cell population (CD4^-^CD8^-^CD19^-^TCRγδ^-^), the total T-cell fraction was first blocked with FcR blocker and then labeled with PE-conjugated antibodies against CD4 (BioLegend, cat. no. 300508, RRID: AB_314076), CD8α (BioLegend, cat. no. 301051, RRID: AB_2562056), CD19 (BioLegend, cat. no. 302208, RRID: AB_314238), and TCRγδ (BD Biosciences, cat. no. 561994, RRID: AB_10926212). Subsequently, the non-DNT cells were removed using the EasySep™ Human PE Positive Selection Kit II (STEMCELL Technologies, cat. no. 17666). The flow-through fraction containing enriched DNT cells was harvested and maintained in IMDM Medium (Thermo Fisher Scientific, cat. no. 31980097) supplemented with IL-2 (PeproTech, Cranbury, NJ, USA; cat. no. 200-02-100UG; 20 IU/mL), IL-7 (PeproTech, cat. no. 200-07-10UG; 10 ng/mL), and IL-27 (PeproTech, cat. no. 200-38-100UG, 20 ng/mL). All cultures were supplemented with fresh cytokines on Day 3. On Day 4, DNT cells were added to the HMDM culture at a 1:2 ratio. The co-culture system was then stimulated with LPS (50 ng/mL) and recombinant human IFN-γ (InvivoGen, San Diego, CA, USA; cat. no. rcyec-hifng, 50 ng/mL) in the presence of M-CSF. After 48 hours of continuous co-culture and stimulation, cells were harvested on Day 6.

### Low-input SMART-seq of DNT-HMDM co-culture cells

Total RNA of DNT-HMDM co-culture cells of Day 6 were extracted for low-input SMART-seq to evaluate the transcriptional profiling. A total of 1,000 to 5,000 cells were harvested and resuspended in lysis buffer containing 10% Triton X-100 (final concentration adjusted to 0.1%-0.2%) and recombinant RNase inhibitor (Thermo Fisher Scientific, cat. no. AM2696). To initiate the reaction, dNTPs and the S2-oligo(dT) primer (5’-AAGCAGTGGTATCAACGCAGAGTACTTTTTTTTTTTTTTTTTTTTTTTTTTTTTTVN-3’) were added to the cell suspension. The mixture was incubated at 72°C for 3 minutes to denature the RNA secondary structures and facilitate primer annealing, followed by an immediate incubation on ice for at least 1 minute to prevent re-annealing.

The reverse transcription (RT) master mix was prepared, consisting of RT buffer (BGI, Shenzhen, China; cat. no. LS-EZ-B00005A), RNase inhibitor, TransFlex III reverse transcriptase (BGI, cat. no. LS-EZ-E00027P), S2-TSO (Template Switching Oligo, 5’-AAGCAGTGGTATCAACGCAGAGACTG/rG//rG//LNA_G/, a locked nucleic acid (LNA) as the last base at the 3′ end), DTT, and betaine. The reaction was performed using the following thermal profile: 42°C for 30 minutes, followed by 10 cycles of 50°C for 2 minutes and 42°C for 2 minutes to enhance the synthesis of full-length cDNA, and a final inactivation at 85°C for 5 minutes.

The resulting cDNA was enriched by adding a PCR master mix containing S2-primer (5’-AAGCAGTGGTATCAACGCAGAGT-3’) and a high-fidelity DNA polymerase (Roche, cat. no. KK2602). The amplification program was initiated at 95°C for 3 minutes, followed by 15 cycles of denaturation at 98°C for 15 seconds, annealing at 65°C for 30 seconds, and extension at 72°C for 3 minutes, with a final extension at 72°C for 5 minutes. The amplified cDNA was purified using VAHTS DNA Clean Beads (Vazyme, cat. no. N411-01) at a 0.6× ratio to remove primer dimers and short fragments. Finally, the size distribution and concentration of the cDNA library were assessed using an Agilent 2100 Bioanalyzer. The cDNA library was fragmented and sequenced on an MGI DNBSEQ-Tx sequencer.

Bulk RNA-seq raw sequencing reads in FASTQ format were subjected to fastp (v0.20.1) to remove adapter sequences and filter reads with low-quality bases (Phred score < Q20). The filtered clean reads were aligned to the human reference genome (GRCh38, GENCODE v38) using the STAR aligner (v2.7.6a). The resulting coordinate-sorted BAM files were used for transcript quantification through featureCounts (Subread v2.0.6). Only fragments that were uniquely mapped and properly paired (for paired-end data) were assigned to gene features.

### Efferocytosis assay and live-cell imaging

HMDMs and T cell subsets (bulk T or DNT cells) were prepared and co-cultured at a 1:2 ratio as detailed in the “DNT isolation and co-culture with HMDM” section. To prepare apoptotic targets for the efferocytosis assay, log-phase Jurkat cells were subjected to UV irradiation for 5 min and incubated for 4h at 37°C, routinely yielding ∼80% early apoptotic (Annexin V^+^ PI^-^) cells as verified by flow cytometry using the Annexin V-FITC Apoptosis Detection Kit (Beyotime, cat. no. C1062M). The resulting apoptotic Jurkat cells were washed with pHrodo® Wash Buffer for Incucyte® (Sartorius, cat. no.4659), resuspended in pHrodo ® Labeling Buffer for Incucyte® (1×10^6^ cells/mL, Sartorius, cat. no.4658), and labeled with 100 ng/mL pHrodo® Red Cell Labeling Dye for Incucyte® (Sartorius, cat. no.4649) for 1 h at 37°C. After washing to remove excess dye, the labeled apoptotic targets were added to the day 6 HMDM co-cultures at a density of 2.5 × 10^5^ cells per well. To establish a negative control for phagocytosis, designated co-culture wells were pre-treated with the actin polymerization inhibitor Cytochalasin D (10 μg/mL; Thermo, cat. no. PHZ1063) for 1 h prior to the addition of labeled apoptotic Jurkat cells. Phagocytosis was monitored continuously, and efferocytosis was quantified using the Total Integrated Intensity metric (RCU × μm²/Image). For statistical evaluation, quantitative comparisons were performed at the specific timepoint corresponding to peak phagocytic activity (maximum Total Integrated Intensity).

## Data availability

All raw and processed human single-cell RNA sequencing data generated in this study have been deposited in the China National GeneBank DataBase (CNGBdb) under accession number CNP0008639. Human spatial transcriptomics data have been deposited in CNGBdb under accession number STS0000444. Raw and processed scRNA-seq data in T cell transfer colitis model were deposited in GEO database (GSE323978). All other data supporting the findings of this study are available within the paper and its supplementary materials. Additional materials and information are available from the corresponding author upon reasonable request. Source data are provided with this paper.

## Acknowledgments

We thank Fengjie Lu at the spatial-omics platform of the First Affiliated Hospital, Zhejiang University School of Medicine and Qiong Huang at the Core Facilities, Zhejiang University School of Medicine for their technical support and members of the Chan Lab for discussion and suggestions. This work was also supported by the Zhejiang Key Laboratory of Spatial Omics. We would like to thank DCS Cloud (https://cloud.stomics.tech) for providing the computational resources and software support necessary for this study. We thank China National GeneBank, BGI Research, Shenzhen for data storage, open use, and management. This work was supported by the Ministry of Science and Technology of China (Grant No. 2024YFA1306803 to FKMC) and the Key R&D Program of Zhejiang Province, China (to FKMC).

## Author contributions

Conceptualization: FKMC, JWY, Y.Li

Methodology: JQY, Y.Liu, XXL, FW

Investigation: JWY, Y.Liu, JQY, Y.Li, XXL, FW, ZYJ

Visualization: JWY, Y.Liu, JQY, XXL, FW, Y.Li

Funding acquisition: FKMC

Project administration: JWY, XYC, JHL, XYZ, XWL

Resources: YC, ZS, JZ, CHY, XL, XZ

Supervision: FKMC, Y.Li

Writing – original draft: JWY, Y.Li, FKMC

Writing – review & editing: JWY, Y.Li, FKMC, SYL, YQY, ZYJ

## Supplementary Information

Supplementary Table 1. Summary of patient clinical characteristics.

Supplementary Table 2. Region-specific top 100 marker genes.

Supplementary Table 3. Marker genes of scRNA-seq–defined cell subsets.

Supplementary Table 4. Differentially expressed genes of the MMD subsets in Crohn’s disease patients.

Supplementary Table 5. Marker genes of the MMD subset in the T cell–transfer colitis model.

Supplementary Table 6. Differentially expressed genes of the MMD subsets in the T cell–transfer colitis model.

Supplementary Table 7. Transcriptomic data and gene sets from DNT–HMDM co-culture.

Supplementary Table 8. Total integrated intensity for efferocytosis assay.

Supplementary Table 9. List of antibodies used for mIHC.

Supplementary Data 1. The sample information and transcriptomic matrix data (RNA-seq) of DNT and HMDM co-culture

**Extended Data Fig. 1 Quality control and anatomical validation of Stereo-seq data in the CD mucosae. a,** Violin plots showing the distribution of total unique molecular identifier (UMI) counts (left) and the number of detected genes (right) across all 13 Stereo-seq chips (17 tissue sections). **b,** Overview of 17 tissue sections (UNT, n = 5; NR, n = 7; R, n = 5) from 13 Stereo-seq chips (UNT, n = 4; NR, n = 5; R, n = 4). **c-e,** H&E-stained images of intestinal mucosa sections corresponding to UNT (c), NR (d), and R (e) groups used for Stereo-seq. Each panel is labeled with the clinical ID followed by the corresponding Stereo-seq tissue section ID. Scale bars, 1 mm. **f,** Spatial distribution of total UMI counts across tissue sections, demonstrating consistent sequencing depth and data quality. **g,** Comprehensive spatial annotation of 17 tissue sections. Unsupervised clustering defined seven transcriptionally and anatomically distinct domains: aggregated lymphoid nodules (ALN), muscularis mucosae (MM), intestinal ciliated epithelium (ICE), small intestinal epithelium (SIE), colon epithelium (CE), intestinal crypt (IC), and lamina propria (LP). **h,** Spatial validation of anatomical domains using canonical marker gene expression. Representative sections show the spatial localization of *EPCAM* (epithelium), *MYL9* (smooth muscle), *PTPRC* (immune cells), *PRAP1* (ciliated/specialized epithelium), *CEACAM5* (colon epithelium), and *OLFM4* (intestinal crypts).

**Extended Data Fig. 2 Spatial distribution of IBD genetic risk and molecular features of the ALNs. a,** Representative spatial maps showing tissue region annotation (left) and the spatial expression of lymphoid follicle-associated markers, including *HLA-DRA* (MHC class II), *ERAP2, CCR7* (T cell recruitment), *BACH2, CXCL13* (B cell chemoattractant), *LTB* (lymphotoxin β), and *BCL6* (germinal center marker). Color scale indicates expression levels or scores from low to high. **b,** Spatial projection of IBD genetic risk scores (gsMap scores) across 17 tissue sections (UNT, n = 5; NR, n = 7; R, n = 5). **c,** Radar plots showing mean normalized expression of representative IBD risk genes (*HLA-DRA, ERAP2, CCR7,* and *BACH2*) across the seven anatomical domains. Concentric circles indicate reference values for the normalized expression scale. **d,** Spatial expression of *TNF* across the 17 intestinal tissue sections. **e,** Box plots comparing gsMap scores among UNT (n = 5), NR (n = 7), and R (n = 5) groups across seven anatomical domains: ALN, colon epithelium (CE), intestinal ciliated epithelium (ICE), intestinal crypt (IC), lamina propria (LP), muscularis mucosae (MM), and small intestinal epithelium (SIE). Only tissue sections containing the indicated domain were included in each comparison. *P* values were determined by the two-sided Wilcoxon rank-sum test. Data are presented as median with IQR.

**Extended Data Fig. 3 Trajectory inference and divergent transcriptional programs in ALNs across clinical outcomes. a,** PCA plots of ALN spots from individual patient tissue sections (colored by clinical group and tissue section ID) projected onto PC2 and PC3. **b,** Diffusion map visualization of individual ALN spots used for Palantir trajectory inference, colored by tissue section ID. **c,** Kinetic expression profiles of *TNF, TNFRSF1A* (TNFR1)*, TNFRSF1B* (TNFR2) and inflammatory mediators (*STAT1, HLA-DRA*) along the R-ALN (orange) and NR-ALN (blue) pseudotime trajectories. **d,** Volcano plot comparing differential gene expression between R-ALNs (n = 5) and NR-ALNs (n = 7). **e-f,** Enrichment analysis of genes upregulated along the R trajectory (e) and NR trajectory (f) within the ALNs. *P* values for (d), (e) and (f) were determined by the two-sided Wilcoxon rank-sum test. **g-h,** Pearson correlation between gene set scores for antimicrobial humoral response (g) and inflammatory response (h) and Palantir pseudotime across ALN spots from NR-ALNs (blue, n = 7 tissue sections) and R-ALNs (orange, n = 5 tissue sections). Correlation coefficients (r) and *P* values are indicated.

**Extended Data Fig. 4 Single-cell RNA sequencing (scRNA-seq) landscape and cell-type annotation of the CD mucosae. a**, Quality control metrics across 19 CD mucosal samples (UNT, n = 7; NR, n = 6; R, n = 6), showing the distribution of the number of genes detected per cell (top) and total UMI counts (bottom). **b,** Integrated UMAP visualization of the full scRNA-seq dataset, color-coded by clinical group. **c,** Dot plot showing expression of canonical marker genes used to define major cell lineages, including B cells (*MS4A1*), T cells (*CD3E*), endothelial cells (*PECAM1*), epithelial cells (*EPCAM*), mesenchymal cells (*COL1A1*), monocyte/macrophage/DC subsets (MMD; marker genes: LYZ, CD68), and plasma cells (*SDC1*). **d-i,** Sub-clustering visualizations and marker gene validation for major cell compartments: mesenchymal cells (d), B cells (e), epithelial cells (f), MMD compartment (g), plasma cells (h), and T cells (i).

**Extended Data Fig. 5 Spatial distribution and abundance of mucosal cell types across anatomical domains. a,** Heatmap showing the Cell2location-predicted spatial localization probabilities of scRNA-seq-defined cell types across seven regions: aggregated lymphoid nodules (ALN), intestinal ciliated epithelium (ICE), colon epithelium (CE), muscularis mucosae (MM), intestinal crypt (IC), small intestinal epithelium (SIE), and lamina propria (LP). The color scale indicates cell probability. **b**, Bar charts showing the estimated abundance of each cell type within seven anatomical domains, stratified by clinical group. **c,** Dot plot illustrating the differential cell abundance between R (n = 5) and NR (n = 7) tissue sections across all spatial domains. Dot color represents the log_2_ fold change (R vs. NR) and dot size represents −log_10_(*P* value). *P* values were determined by the two-sided Wilcoxon rank-sum test. \**P* < 0.05.

**Extended Data Fig. 6 Molecular characterization of *IL10*^+^*EOMES*^+^ TCRαβ DNTs and comparison with CD4^+^ Tregs. a,** Heatmap showing Z-score normalized expression of functional gene modules across T cell subsets. Bottom rows indicate the presence of this population in three independent external datasets. **b,** UMAP visualizations from three published CD datasets confirming the presence of the *IL10*⁺*EOMES*^+^ DNT population (red circles). **c,** Dot plots showing expression of *IL10*⁺*EOMES*^+^ DNT marker genes (e.g., *IL10*, *EOMES*, *AFF3*, *HLA-DRA*) across three independent external CD datasets. **d-e,** Spatial diffusion maps of CD4⁺ Tregs (**d**) and *FOXP3* expression (**e**) along NR-ALN (blue, n = 7) and R-ALN (orange, n = 5) pseudotime trajectories, with kinetics shown in the inset. **f**, Pearson correlation between CD4⁺ Treg proportion and inflammatory response score across ALN spots (r = −0.1, *P* = 0.00016).

**Extended Data Fig. 7 Overview of the COMET pipeline. a,** Schematic of the COMET (<u>CO</u>mbinatorial <u>M</u>arker <u>E</u>xpression <u>T</u>yping) pipeline for mIHC image analysis. (1) Whole-slide images (WSI) were tiled into overlapping fields of view. (2) Individual marker channels were extracted for each tile. (3) Channels were independently normalized and fused into nuclear and membrane/cytoplasmic signal images. (4) Cell segmentation was performed using Cellpose-SAM, followed by deduplication to eliminate double-counting of cells in overlapping tile regions. (5) Per-cell marker positivity probabilities were predicted using Nimbus. (6) For classification, an Otsu baseline threshold was calculated for each channel. Expert-annotated target cells served as the ground truth to determine the optimal correction factor *k* by maximizing the F1 score for each marker combination. (7) Classified data are exported to QuPath for visual inspection and spatial statistical analysis. **b,** Segmentation performance evaluated on 5,806 expert-annotated cells across unnormalized and normalized conditions. Precision, recall, and F1 scores are shown for individual fields of view (FOV), with paired comparisons between conditions. *P* values were determined by the Wilcoxon signed-rank test. **c,** Cumulative global F1 score as a function of the number of evaluated cells for unnormalized (F1 = 0.832) and normalized (F1 = 0.874) pipelines. Dashed lines indicate the final cumulative F1 score for each condition. **d,** Marker-level classification performance evaluated on 1,654 expert-annotated cells. Bar plots show Precision, recall, and F1 scores for each marker (CD3ε, CD4, CD8α, EOMES, TCRβ) comparing default threshold (probability = 0.5, gray) and *k*-optimized threshold (pink). Dashed lines indicate the theoretical maximum score for each marker. **e,** DNT classification performance evaluated against expert annotation of TCRβ⁺EOMES⁺CD3⁺CD4⁻CD8α⁻ DNT cells (208 expert-annotated cells). Bar plots show Precision, recall, and F1 scores comparing default (probability = 0.5), unnormalized *k*-optimized, and normalized *k*-optimized pipelines.

**Extended Data Fig. 8 Spatial identification, area quantification, and T cell composition of the two main T cell-rich niches in the CD mucosae. a,** Representative mIHC images showing the spatial distribution of T cells (CD3ε in red; DAPI in blue) in the intestinal mucosa of UNT, NR, and R tissue sections. Two distinct types of T cell-rich aggregates were identified: ALN, which represents organized lymphoid structure, and focal T cell infiltrates (FTI), which is smaller aggregate typically located near the epithelial layer. Scale bar, 200 μm. **b,** Area occupied by ALN (left) and FTI (right), normalized to total DAPI area, across the indicated patient groups. For ALN analysis: UNT, 10 regions from 4 patients; NR, 4 regions from 3 patients; R, 5 regions from 4 patients. For FTI analysis: UNT, 25 regions from 5 patients; NR, 40 regions from 7 patients; R, 18 regions from 5 patients. *P* values were determined by Kruskal-Wallis test with Dunn’s post hoc correction. Data are presented as median with IQR. **c,** Representative large-scale mIHC image of an ALN (left) and seven high-magnification regions of interest (ROI 1–7, right) showing *in situ* validation of the EOMES^+^TCRβ^+^ DNT population. For each ROI, the left panels show positive markers (CD3ε/TCRβ/EOMES) and the right panel shows negative markers (CD4/CD8α) for the DNTs. White arrowheads indicate the identified EOMES^+^TCRβ^+^ DNT cells. Scale bars, 200 μm (large field) and 10 μm (ROIs). **d-e,** Quantification of T cell sub-populations by mIHC within ALN (d), and FTI (e). Bars represent the percentage of each subset relative to total T cells, comparing NR (ALN: 4 regions from 3 patients; FTI: 40 regions from 7 patients) and R (ALN: 5 regions from 4 patients; FTI: 18 regions from 5 patients) groups. *P* values were determined by the two-sided Wilcoxon rank-sum test. Data are presented as median with IQR.

**Extended Data Fig. 9 Transcriptomic characterization and tissue-adaptation trajectory of peripheral *IL10*⁺*EOMES*⁺ DNTs. a**, UMAP visualization of T/NK cell subsets from PBMC scRNA-seq data, with *IL10*⁺*EOMES*⁺ DNTs highlighted. **b**, Heatmap showing mean expression of *IL10*^+^*EOMES*^+^ DNT marker genes across PBMC T/NK cell subsets. **c**, Scatter plot showing the transcriptome-wide correlation of mean gene expression between PBMC and tissue *IL10*^+^*EOMES*^+^ DNTs (Pearson r = 0.8896). **d,** Radar plots comparing module scores for tissue migration-related functional programs (adhesion, diapedesis, egress, and retention) across T cell subsets in PBMC (left) and tissue (right) compartments. **e,** PAGA-based pseudotime analysis of *IL10*^+^*EOMES*^+^ DNT cells rooted at the PBMC centroid (left), with cells colored by pseudotime value, and the corresponding UMAP colored by compartment of origin (right; PBMC vs. Tissue). **f,** Violin plots with embedded box plots comparing pseudotime values between PBMC *IL10*^+^*EOMES*^+^ DNTs (n = 326) and tissue *IL10*^+^*EOMES*^+^ DNTs (n = 30). *P* value was determined by the two-sided Wilcoxon rank-sum test.

**Extended Data Fig. 10 The CXCL12–CXCR4 chemotaxis facilitates recruitment of *IL10*^+^*EOMES*^+^ DNTs to the mucosal ALNs. a,** Representative mIHC images showing spatial protein expression of CXCR4 within an ALN. High-magnification insets (right) show a representative EOMES^+^TCRβ^+^ DNT cell (white arrow) expressing CXCR4. Channels: CD3ε (magenta), CD4 (orange), CD8α (cyan), TCRβ (yellow), EOMES (green), CXCR4 (red), and DAPI (blue). Scale bar, 100 μm (main) and 10 μm (inset). **b,** Bar chart showing the relative contribution of chemotactic signaling pathways. CXCL12–CXCR4 represents the dominant chemotactic interaction in the CD mucosa. **c,** Violin plots illustrating CXCL12–CXCR4 pathway communication strength as sender (left) and receiver (right) across seven mucosal domains: ALN, colon epithelium (CE), intestinal ciliated epithelium (ICE), intestinal crypt (IC), lamina propria (LP), muscularis mucosae (MM), and small intestinal epithelium (SIE). **d,** Spatial diffusion maps of *CXCL12* and *CXCR4* along the NR-ALN and R-ALN pseudotime trajectories, with kinetics shown in the inset. **e,** Spatial maps showing the coordinated expression of *CXCR4* and *CXCL12* (left), alongside Cell2location-predicted spatial distribution of *CXCL12*⁺ fibroblasts, endothelial cells, and *IL10*⁺ DNTs (right).

**Extended Data Fig. 11 Spatial enrichment and cell-cell communication of the IL-10 signaling axis within the ALN niche. a,** Spatial maps showing expression of *IL10*, *IL10RA*, *IL10RB*, and the IL-10 pathway score across UNT (n = 5), NR (n = 7), and R (n = 5) tissue sections. **b,** Radar plots quantifying the mean expression of *IL10, IL10RA*, and *IL10RB*, and the mean IL-10 pathway score across the seven identified anatomical domains. Concentric circles indicate reference values for the normalized expression scale. **c,** Chord diagram showing *IL10*– *IL10RA*/*IL10RB*–mediated sender–receiver communication networks, inferred from scRNA-seq data using CellChat.

**Extended Data Fig. 12 Compositional and functional remodeling of macrophage subsets in response to anti-TNF therapy. a,** Box plots comparing the proportions of various MMD subsets among UNT, NR and R groups, inferred from scRNA-seq data. *P* values were determined by the two-sided Wilcoxon rank-sum test. Data are presented as median with IQR. **b-c,** External validation of MMD subset proportions in an independent CD cohort (Thomas T, *et al*.). UMAP visualization of MMD subsets (b), and comparison of their proportions between NR (n = 33) and R (n = 68) groups (c). *P* values were determined by the two-sided Wilcoxon rank-sum test. Data are presented as median with IQR. **d,** Number of significantly up- and downregulated differentially expressed genes (DEGs) between R (n = 6) and NR (n = 6) across MMD subsets, inferred from scRNA-seq data in this study. **e,** Volcano plots showing DEGs in *MERTK*⁺ (left) and *TNF*⁺ (right) macrophages between R (n = 6) and NR (n = 6). *P* values for (d) and (e) were determined by the two-sided Wilcoxon rank-sum test with Benjamini–Hochberg correction. **f,** Pearson correlation between *MERTK*⁺ macrophage signature scores and local efferocytosis module scores in tissue sections from UNT (r = 0.351, n = 5), NR (r = 0.213, n = 7), and R (r = 0.593, n = 5) groups, inferred from Stereo-seq data.

**Extended Data Fig. 13 Spatial coupling between EOMES^+^TCRαβ DNTs and MerTK⁺ macrophages. a,** Bar charts showing the percentage of MerTK⁺ macrophages within the total CD68^+^ macrophage population across three distinct mucosal compartments within the tissue sample. *P* values were determined by the two-sided unpaired Student’s t-test. Data are presented as mean ± SEM. **b,** Spatial segmentation maps showing the distribution of MerTK⁺CD68⁺ macrophages (cyan) and EOMES⁺TCRβ⁺ DNTs (magenta) within ALNs and FTIs. **c,** Spatial regression analysis showing the Pearson correlation between MerTK signal intensity and local CD3⁺ T cell density (Gaussian kernel, σ = 50 pixels). **d,** Schematic diagram illustrating the computational method used to calculate median nearest-neighbor distance between T cell subsets and MerTK⁺ macrophages. **e,** Schematic of cross-type spatial statistics. MerTK⁺ macrophages were defined as anchor cells (_i_) and T cell subsets as query cells (_j_). **f-g,** Spatial clustering of T cell subsets around MerTK⁺ macrophages in NR (n = 4) and R (n = 5) samples. Cross-type pair-correlation gᵢⱼ(r) in (f) and Ripley’s Lᵢⱼ(r) in (g) were used to quantify spatial associations between MerTK⁺ macrophages and the indicated T cell subsets in ALNs. **h,** Random-labeling permutation tests for spatial enrichment of EOMES^+^TCRβ^+^ DNT cells. Histograms show the null distribution of mean ΔAUC values obtained from 199 random-labeling permutations for gᵢⱼ(r) (5–25 μm), comparing EOMES^+^TCRβ^+^ DNT cells with TCRβ^+^ (CD4^+^ and CD8α^+^) T cells. Red vertical lines indicate the observed values. *P* values were calculated as the fraction of permutations with statistics at least as extreme as observed.

**Extended Data Fig. 14 The role of T cell-derived IL-10 in macrophage functional differentiation and mouse experimental colitis. a,** Body weight change (percentage of initial weight) in *Rag1*^−/−^ mice following adoptive transfer of wild-type (WT, n = 6) or *Il10*^−/−^ (n = 6) naïve CD4^+^ T cells. **b-c,** Representative H&E-stained sections of the colonic mucosa (b) and corresponding histological scores (c) at 4 weeks post-transfer. Insets in (b) show high-magnification views of mucosal inflammation. *P* value was determined by the two-sided unpaired Student’s t-test. Data are presented as mean ± SEM. Scale bars, 200 μm (main) and 100 μm (insets). **d,** UMAP visualization of the integrated scRNA-seq dataset from the murine intestinal mucosa, identifying major epithelial, immune and stromal cell lineages. **e-f,** Feature plots (e) and dot plot (f) illustrating cluster-specific expression of *Il10* across WT and *Il10*⁻/⁻ groups.

**Extended Data Fig. 15 In vitro co-culture of HMDMs with IL-10^+^TCRαβ^+^ DNTs stimulates macrophage phagocytosis. a,** Schematic workflow for isolation and co-culture of primary human cells from PBMCs of CD patients. TCRαβ⁺ DNTs were enriched via MACS-based negative selection (depletion of CD4⁺, CD8⁺, and TCRγδ⁺ populations) and cultured with IL-2 (20 IU/mL), IL-7 (10 ng/mL), and IL-27 (20 ng/mL) for 4 days. Monocytes were isolated via CD14⁺ MACS-based positive selection and differentiated into HMDMs with human M-CSF for 4 days. **b,** Representative flow cytometry plots showing the frequency of CD3^+^ T cells in total PBMCs (left) and after T cell enrichment (right). **c,** Representative flow cytometry plots showing CD4⁺ and CD8⁺ T cell distribution before (left) and after (right) double-negative enrichment, confirming depletion of CD4⁺ and CD8⁺ cells and enrichment of CD4⁻CD8⁻ cells. **d,** Histogram showing the purity of the TCRαβ⁺ subset within the purified DNT population. **e**, Representative flow cytometry plot of Annexin V and propidium iodide (PI) staining of Jurkat cells after UV irradiation (5 min), confirming efficient induction of apoptosis. **f**, Representative live-cell fluorescence microscopy images of HMDMs co-cultured with pHrodo-Red-labeled apoptotic Jurkat cells at 6 h 40 min under three conditions: HMDM + labeled Jurkat (left), HMDM + labeled Jurkat + TCRαβ⁺ DNT (middle), and HMDM + labeled Jurkat + total T cells (right). Red fluorescent puncta (arrows) indicate uptake of apoptotic cells by HMDMs. Scale bars, 200 μm.

**Extended Data Fig. 16 Proposed model of IL-10⁺ EOMES⁺ DNT cell-mediated tissue repair.** In the NR-ALN, the local immune microenvironment is dominated by plasma cells (PC) and TNF⁺ macrophages, with transcriptional programs enriched for inflammatory response, antimicrobial humoral response, and type-II interferon signaling. In the R-ALN, a distinct repair niche emerges, characterized by the accumulation of IL-10⁺ EOMES⁺ DNTs and MerTK⁺ macrophages. The lower panel depicts the proposed cellular mechanism within the ALN repair niche. Circulating IL-10⁺ EOMES⁺ DNTs, which are more abundant in responders, initially express CCR7 to home toward CCL21-rich ALN regions, while tissue-resident DNTs express CXCR4, facilitating retention and recruitment within the ALN repair niche via CXCL12 secreted by local fibroblasts and endothelial cells. Within the ALN niche, IL-10^+^EOMES^+^ DNTs may support MerTK⁺ macrophage-mediated efferocytosis. This coordinated interplay between DNTs and MerTK⁺ macrophages is proposed to facilitate resolution of inflammation and promote mucosal healing.

